# BAF mobility tunes nuclear mechanics to enable confined invasion in glioblastoma

**DOI:** 10.64898/2026.12.17.774231

**Authors:** S Peeters, H Kim, M Joy-Immediato, R Mehta, R Timmer, I Decuypere, L Ergot, C.P Oksvold, M Verschuuren, S De Beuckeleer, L De Cock, N. A Wadephul-Emden, T Nuyttens, Ø Ødegård-Fougner, E Terriac, J De Waele, M Piel, S Etienne-Manneville, F De Smet, H Hu, S Gabriele, W.H De Vos, C Campsteijn

## Abstract

Invasive glioblastoma (GBM) cells traverse a mechanically challenging microenvironment, shaped by elevated intracranial and intratumoural pressure, peritumoural oedema, and confinement within a dense extracellular matrix. How these constraints influence invasion and how cells adapt to them remains unclear. Here, we show that GBM cell nuclei experience pervasive mechanical stress, manifested by nuclear dysmorphia and frequent loss of nuclear envelope (NE) integrity. Using proximity proteomics, we identified an NE-associated mechano-regulatory hub selectively enriched in invasive GBM cells, comprising lamin A/C, Leucine-Rich Repeat-Containing protein 59 (LRRC59), and Vaccinia-Related Kinases (VRK). Functional analyses revealed that these factors converge on barrier-to-autointegration factor (BAF), a critical chromatin-NE tether and first responder to NE ruptures. Beyond its established role in NE repair, we found that dynamic regulation of BAF at the NE emerged as a broader mechano-adaptation required for GBM cell line invasion. Both excessive stabilization and hypermobility of BAF impaired invasion, and selective perturbation of BAF mobility increased nuclear stiffness, compromised nuclear deformability, and promoted overall chromatin compaction. Together, our findings establish that precise control of BAF dynamics at the NE-chromatin interface is essential for the transient elastic nuclear deformations that enable confined migration and reveal nuclear mechano-resilience as a selective vulnerability that could be exploited to curb GBM invasiveness.

## Introduction

Glioblastoma (GBM) is the most common and aggressive primary brain tumour in adults, with median survival of ∼15 months despite multimodal therapy^1,2^ . Its poor prognosis is caused by the extreme phenotypic heterogeneity of GBM cells and their diffuse invasion into healthy brain tissue, which limits treatment efficacy and drives recurrence rates above 90% ^3^. GBM develops within a biomechanically challenging microenvironment, as the cranium imposes firm spatial restrictions, while tumour expansion and accompanying oedema progressively elevate intratumor and parenchymal pressures^4^. Where normal brain tissue stiffness is typically lower than 0.1 kPa, GBM tumours can attain stiffness levels up to 10 kPa, directly correlating with unfavourable patient prognosis^5,6^. To navigate this challenging microenvironment, GBM cells exploit, among others, long cellular protrusions (microtubes) as fibre-like tracks for rapid, directional migration, enabling highly infiltrative growth^7^.

As central mechanosensor, the nucleus integrates mechanical inputs through its chromatin and nuclear envelope (NE), which together determine nuclear stiffness and deformability^8,9^. Different expression levels of NE components such as lamin A/C, lamin B1 and lamin B receptor (LBR) are thought to tune intrinsic nuclear mechanical properties to regulate nuclear shape and increase deformability for confined cell migration^10–12^, but also to control microenvironment sensing (proprioception) and force-triggered migration^13,14^. Recent data suggest that tumour cells exploit these principles to meet the biomechanical challenges associated with tumour crowding and invasion^15,16^. However, both molecular changes that weaken the nuclear lamina or those that rigidify the nucleus can predispose cells to nuclear envelope rupture (NER)^8,17,18^ compromising nucleocytoplasmic compartmentalization, and promoting DNA damage, genome instability and sterile inflammation^19,20^. While these alterations may fuel tumour aggressiveness at early stages, persistent or excessive NE damage has been reported to compromise cell fitness^18,21,22^, implying that mechano-adaptive programs are required for cancer cell resilience during invasion. Emerging evidence hints toward molecular signatures of mechano-adaptation in GBM, including elevated levels of lamin A/C, B1 and LAP2, which have been found to correlate with poor prognosis^23–26^. Moreover, markers of NER, such as focal accumulation of barrier-to-autointegration factor (BAF) have been observed in GBM patient tissue^27^. Yet how nuclear mechanics influence GBM progression and invasion remains unclear.

Here, we show that GBM nuclei experience extensive mechanical stresses through nuclear deformation and NER in patient-derived tissue and cell lines. Using proximity proteomics, we identify a mechano-regulatory hub that is enriched at the NE of invasive GBM cells, and which converges on BAF regulation. Disruption of this hub through depletion of BAF regulators or near-endogenous expression of BAF mutants, alters BAF mobility, increases nuclear stiffness, and suppresses confined invasion. These findings position BAF dynamics as a central determinant of nuclear deformability and mechano-resilience during confined migration and reveal a mechano-adaptive vulnerability that may have relevance for GBM aggressiveness.

## Results

### GBM patient tissue exhibits widespread nuclear dysmorphia and nuclear envelope damage

Following on recent observations ^23–26^, we investigated the levels of major NE proteins and nuclear abnormalities in GBM patient biopsies. Immunostaining highlighted extensive intra-tumoral variation in the expression of nuclear lamina components lamin A/C and lamin B1 (Fig. 1A). This translated to broad intra- and inter-tumoural variation in the lamin A/C to lamin B1 ratio, a commonly used indicator of nuclear stiffness ^28^ (Fig. 1A). Additionally, we found that GBM nuclei frequently displayed nuclear dysmorphia including nuclear blebs, constrictions, and kidney-shaped morphologies (Fig. 1A). Reasoning that these NE changes could influence the ability of tumour cells to cope with mechanical stress in the tumour microenvironment, we asked whether they were associated with NE ruptures (NER), a prominent consequence of excessive mechanical stress. Staining patient biopsies for focal accumulation of barrier-to-autointegration factor (BAF), a reporter of recent NE rupture (NER)^29^, showed a high proportion of cells with nuclear focal BAF (Fig. 1B, Suppl. Fig. 1A), consistent with frequent mechanical challenges in the tumour microenvironment. Extending this analysis to a GBM brain tissue microarray focused on the invasive tumour margin of 14 patients, we observed significantly elevated levels of nuclear BAF in SOX2-positive stem-like cancer cells (38±19%) *vs.* surrounding SOX2-negative (predominantly myeloid) cells (18±16%) (Fig. 1C, Suppl. Fig. 1B, C). Together, these findings indicate that nuclei from invasive GBM cells experience extensive mechanical stress.

**Figure 1.**
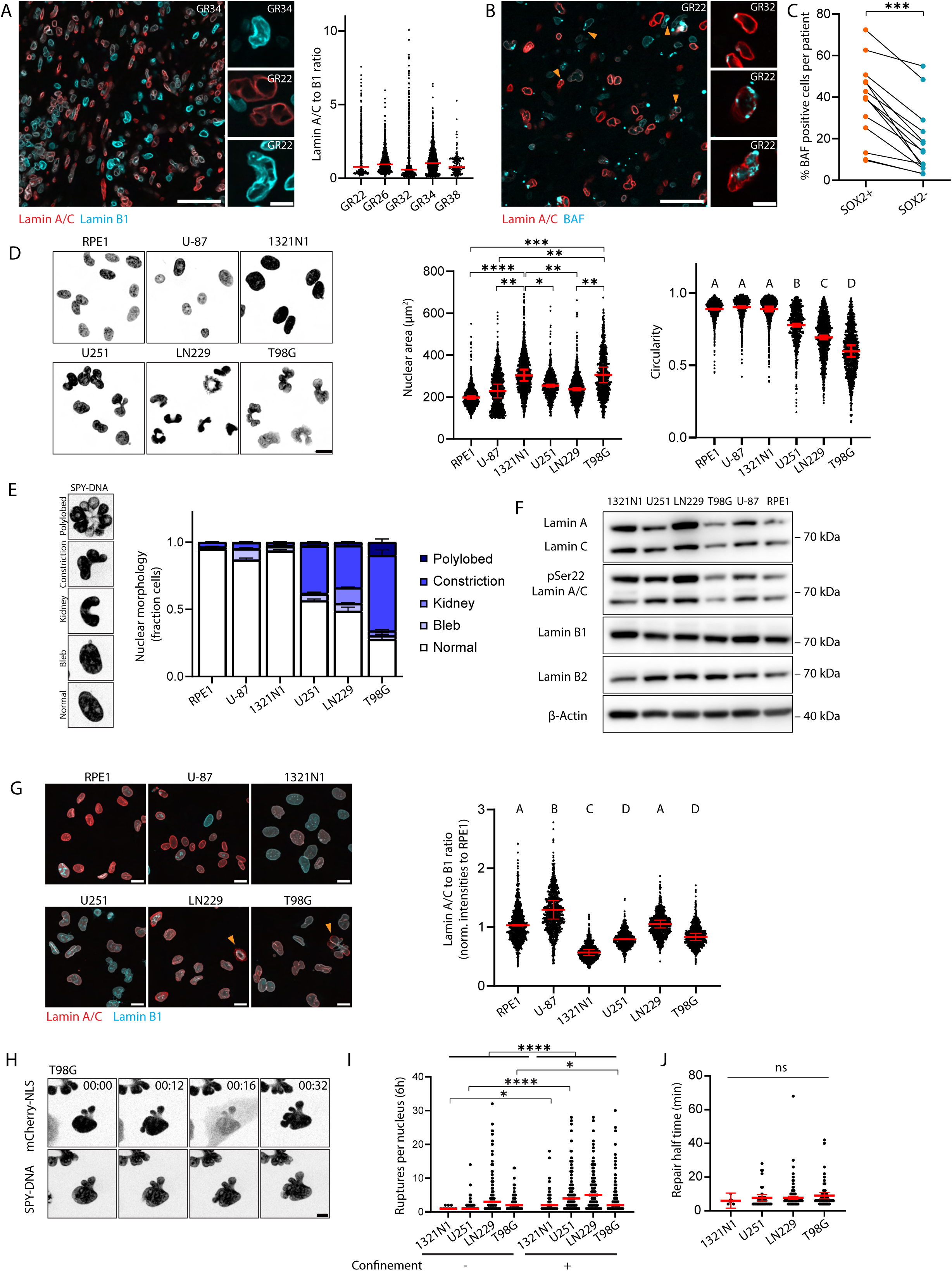
NE stress is pervasive in GBM. **(A)** GBM nuclei show high intra- and inter-patient variability of lamin A/C and B1 levels, and nuclear dysmorphy. Left panel shows representative overview images of IF stained paraffin GBM tissue sections. Scale bars, 50 µm (large image) or 10 µm (inset). Right panel shows quantification of lamin A/C to B1 ratio normalized per patient, with each point representing one nucleus. Lines: median. n= 512 cells (GR22), 1536 cells (GR26), 540 cells (GR32), 1707 cells (GR34), 202 cells (GR38); **(B)** GBM nuclei display ample BAF foci. Representative IF images of paraffin GBM tissue sections. Scale bars, 50 µm (large image) or 10 µm (small image); **(C)** Quantification of the fraction of BAF-positive cells in a GBM tissue micro-array, each point represents a patient. Per patient the fraction of BAF-positive nuclei within the SOX2+ and SOX2- population is shown. N=14. Wilcoxon test (p=0.0001); **(D)** GBM cell lines show a range of nuclear shapes. RPE1 cells are included as non-malignant control. Stills from live-cell imaging of different GBM cell lines stained with SPY650-DNA (no matched contrasting). Scale bar, 20µm. Quantification shows nuclear area and circularity per cell. Error bars represent mean ± SD from 3 (RPE1, U-87 MG), 7 (1321N1) or 4 (U251, LN229, T98G) replicates. n= 1701 cells (RPE1), 1390 (U-87 MG), 2160 (1321N1), 796 cells (U251), 1294 cells (LN229) and 1031 cells (T98G). One-way ANOVA test with Tukey correction on means from each replicate. Area: RPE1 vs U-87 MG (p=0.6400), RPE1 vs 1321N1 (p<0.0001), RPE1 vs U251 (p=0.0609), RPE1 vs LN229 (p=0.3074), RPE1 vs T98G (p=0.0002), U-87 MG vs 1321N1 (p=0.0028), U-87 MG vs U251 (p=0.7227), U-87 MG vs LN229 (p=0.9960), U-87 MG vs T98G (p=0.0059), 1321N1 vs U251 (p=0.0419), 1321N1 vs LN229 (p=0.0039), 1321N1 vs T98G (p>0.999), U251 vs LN229 (p=0.9155), U251 vs T98G (p=0.0709), LN229 vs T98G (p=0.0090); Circularity: RPE1 vs U-87 MG (p=0.9379), RPE1 vs 1321N1 (p>0.9999), RPE1 vs U251 (p<0.0001), RPE1 vs LN229 (p<0.0001), RPE1 vs T98G (p<0.0001), U-87 MG vs 1321N1 (p=0.8942), U-87 MG vs U251 (p<0.0001), U-87 MG vs LN229 (p<0.0001), U-87 MG vs T98G (p<0.0001), 1321N1 vs U251 (p<0.0001), 1321N1 vs LN229 (p<0.0001), 1321N1 vs T98G (p<0.0001), U251 vs LN229 (p<0.0001), U251 vs T98G (p<0.0001), LN229 vs T98G (p<0.0001); **(E)** Different morphological phenotypes within GBM cell lines. Montage shows representative examples of different subphenotypes. Graph shows the fraction of cells in each phenotype for 6 cell lines. Error bars represent mean ± SEM from 3 (RPE1, U-87 MG), 7 (1321N1) or 4 (U251, LN229, T98G) replicates.; **(F)** GBM cell lines show a wide variation in A- and B-type lamin abundance. RPE1 cells are included as non-malignant control. Western blot with specific antibodies against lamin A/C, pSer22 lamin A/C, lamin B1 and lamin B2, with β-actin serving as a loading control. Quantification of western blots in Suppl. Fig. 1E; **(G)** IF staining shows heterogeneity in lamin A/C and B1 levels between GBM cell lines, as well as lamin defects (arrowheads). RPE1 cells were included as non-malignant control. Scale bar, 20µm. Graph shows the quantification of lamin A/C to B1 ratio after normalization of lamin A/C and B1 intensity to their respective means in RPE1. Error bars represent mean ± SD from 3 replicates. n=955 cells for all conditions. Linear mixed model with biological wells and replicates as nested variable, with Tukey correction. RPE1 vs U-87 MG (p=<0.0001), RPE1 vs 1321N1 (p<0.0001), RPE1 vs U251 (p<0.0001), RPE1 vs LN229 (p=0.9900), RPE1 vs T98G (p<0.0001), U-87 MG vs 1321N1 (p<0.0001), U-87 MG vs U251 (p<0.0001), U-87 MG vs LN229 (p<0.0001), U-87 MG vs T98G (p<0.0001), 1321N1 vs U251 (p<0.0001), 1321N1 vs LN229 (p<0.0001), 1321N1 vs T98G (p<0.0001), U251 vs LN229 (p<0.0001), U251 vs T98G (p=0.902), LN229 vs T98G (p<0.0001); **(H)** GBM nuclei spontaneously rupture and repair. Stills from live-cell imaging of T98G mCherry-NLS stained with SPY650-DNA. Scale bar, 10 µm; **(I)** GBM nuclei re-rupture more when they are mechanically confined. Graph shows the number of times a nucleus ruptures during 6h, each point representing one nucleus. Error bars represent median. n= 9 cells (1321N1 unconfined), 36 cells (U251 unconfined), 155 cells (LN229 unconfined), 79 cells (T98G unconfined), 45 cells (1321N1 confined), 148 cells (U251 confined), 132 cells (LN229 confined) and 233 cells (T98G confined). Re-rupture counts (number of ruptures − 1) were analysed with a negative binomial GLM including cell line, confinement and their interaction. To compare the overall effect of confinement, estimated marginal means averaged over cell lines weighted by sample size (rate ratio confined/unconfined 1.93, 95% CI 1.52–2.44, p<0.0001). To compare each cell line with and without confinement, estimated marginal means with Holm correction. 1321N1–unconfined vs 1321N1–confined (p=0.0253), U251–unconfined vs U251–confined (p<0.0001), LN229–unconfined vs LN229–confined (p=0.3189), T98G–unconfined vs T98G–confined (p=0.0253). **(J)** The repair half time for ruptures is not significantly different between GBM cell lines. Each point represents a NER, error bars represent mean ± 95% CI. n= 4 ruptures (1321N1), 42 ruptures (U251), 176 ruptures (LN229) and 63 ruptures (T98G). Log-transformed repair half times were analysed with a linear model on cell line (overall cell line effect, F-test p=0.2754), followed by pairwise comparisons of estimated marginal means with Holm correction: 1321N1 vs U251 (p>0.9999), 1321N1 vs LN229 (p>0.9999), 1321N1 vs T98G (p>0.9999), U251 vs LN229 (p>0.9999), U251 vs T98G (p=0.5075), LN229 vs T98G (p>0.9999).

### Dysmorphic GBM nuclei exhibit increased NE damage but remain proliferative

To mechanistically dissect nuclear mechanics in experimentally tractable models, we turned to a panel of commonly used GBM cell lines: 1321N1, U251, U-87 MG, LN229 and T98G. Consistent with observations in GBM patient tissue (Fig. 1A), all cell lines exhibited nuclear dysmorphia, albeit with variable severity (Fig. 1D, Suppl. Fig. 1D). 1321N1 cells predominantly displayed normal ellipsoid nuclei (86 ± 3%) with the largest remaining fraction of nuclei showing small nuclear blebs (9 ± 2%). In contrast, U251, LN229, and T98G all frequently exhibited pronounced nuclear shape abnormalities, such as nuclear constrictions, donut-shaped and polylobed nuclei (Fig. 1D, E), arising from mitosis or during interphase. In addition, we observed substantial variability in the abundance of A- and B-type lamins within and between cell lines (Fig. 1F, G, Suppl. Fig. 1E-G), with relative differences between western blot and immunofluorescence analysis possibly due to lamin A/C epitope availability. Finally, the presence of heterogenous lamin distribution within nuclei indicated defects in lamina network assembly (Fig. 1G, Suppl. Fig. 1E-G). Thus, central alterations in nuclear morphology and NE composition observed in GBM patient material are recapitulated in GBM cell lines, with LN229 and T98G showing the highest degree of nuclear dysmorphia. Non-transformed neuro-ectodermal retinal pigment epithelial (RPE1) did not display such extensive nuclear dysmorphia (Fig. 1D, Suppl. Fig. 1D), arguing these are cancer-specific features. While analysis of protein levels of other key NE proteins showed variation between GBM cell lines, their levels did not overtly correlate to nuclear dysmorphia (Suppl. Fig. 1H, I). Finally, we used timelapse imaging to quantify nuclear deformability in each cell line, expressed as the covariance of nuclear circularity over time (Suppl. Fig. 1J, K, Suppl. Video 1). While LN229 and T98G exhibited particularly high nuclear deformability and transitions between distinct morphological subtypes, 1321N1 nuclei retained a stable ellipsoid shape (Suppl. Fig. 1J, K).

To determine whether changes in NE shape, deformability and composition affected nuclear resilience towards mechanical stress, we monitored the rate of spontaneous NER in each cell line, by live-cell microscopy, using cytosolic leakage of the nuclear mCherry-NLS compartmentalization reporter as readout ^17^. Consistent with the notion that cell culture on rigid, glass substrates exposes cells to substantial actomyosin tension,^30^ we observed spontaneous, transient NER events occurring in all cell lines (Fig. 1H, I, Suppl. Fig. 1L, Suppl. Video 2). Importantly, NER frequency was elevated in the dysmorphic cell lines LN229 and T98G as compared to 1321N1 and U251 cells (Suppl. Fig. 1M). Kidney-shaped and polylobed nuclei were particularly susceptible to NER (Suppl. Fig. 1M, N, Suppl. Video 3, 4), supporting the notion that morphological irregularities reflect reduced mechanical resilience. Moreover, in polylobed nuclei, mCherry-NLS leakage was often confined to individual lobes, hinting towards the presence of intranuclear diffusion barriers (Suppl. Fig. 1O, Suppl. Video 4)^31^. Despite differences in NER frequency, nuclear re-compartmentalization kinetics were comparable across all cell lines and sequential NER events within individual cells arose at different NE sites (Fig. 1J, Suppl. Fig. 1O, P, Suppl. Video 5). Together with comparable expression levels of the key repair factor CHMP7 across models (Suppl. Fig. 1H), this argued that NE fragility rather than defective NE repair was the underlying cause of repetitive NER. As NE repair was effective, we saw that cells could still undergo cell division, even after repeated NER, and overall proliferation rate was stable in cell lines with high NER rate (Suppl. Fig. 1Q, R). To mimic conditions more relevant to confined GBM growth and invasion, we next subjected cells to controlled spatial confinement using a PDMS-based compression device ^32^ (Suppl. Fig. 1L, S). Cells experiencing prolonged (6h) confinement to 4µm height showed a significant elevation in re-rupture rate (the number of repetitive NER events of a single nucleus), particularly for U251 and LN229 (Fig. 1I), indicative of an increased sensitivity to mechanical load. In contrast, when evaluating NER rate in the first minutes after acute confinement, 1321N1 nuclei remained largely resistant to NER under a confinement regime of 4µm and only showed elevated NER rates at 3µm (Suppl. Fig. 1L, U). Since their nuclear height was in the range of the other cells, this suggests they are more resistant to mechanical stress (Suppl. Fig. 1L, S, U). Collectively, these data demonstrate that nuclear morphology of GBM cells correlates with their resilience to mechanical stress and susceptibility to NER.

### Invasive GBM cells are more mechano-resilient

Having related nuclear dysmorphia and NER prevalence to nuclear mechano-resilience, we next asked whether this influenced their invasive capacity. On 2D substrates, 1321N1 cells displayed high directional motility (speed and directional persistence), followed by LN229, while U251 and T98G were least migratory (Fig. 2A, B). Further comparisons to RPE1 and U-87 MG cell lines indicated that all three migrate faster than the dysmorphic cell lines tested (Suppl. Fig. 2A, B). As this assay does not capture the mechanical constraints encountered during 3D migration, we next embedded GBM cell spheroids into a 3D rat tail collagen type I matrix and monitored cell invasion into the surrounding porous extracellular matrix. Quantification of invasiveness as the relative increase in total area (day 7 vs. day 0; D7/D0) revealed a marked divergence in invasion capacity (Fig. 2C). Invasiveness in 3D did not scale linearly with 2D migration speed (compare Fig. 2A to Fig. 2C). Instead, cell lines exhibiting the lowest mechano-resilience (T98G) invaded far less efficiently than cells with primarily ellipsoid nuclei and high mechano-resilience, 1321N1, followed by U251 (Fig. 1, Fig. 2C). These data are consistent with the idea efficient invasion requires nuclear mechano-resilience, a property that confers resistance to spatial confinement and is reflected by nuclear shape and NER propensity.

**Figure 2.**
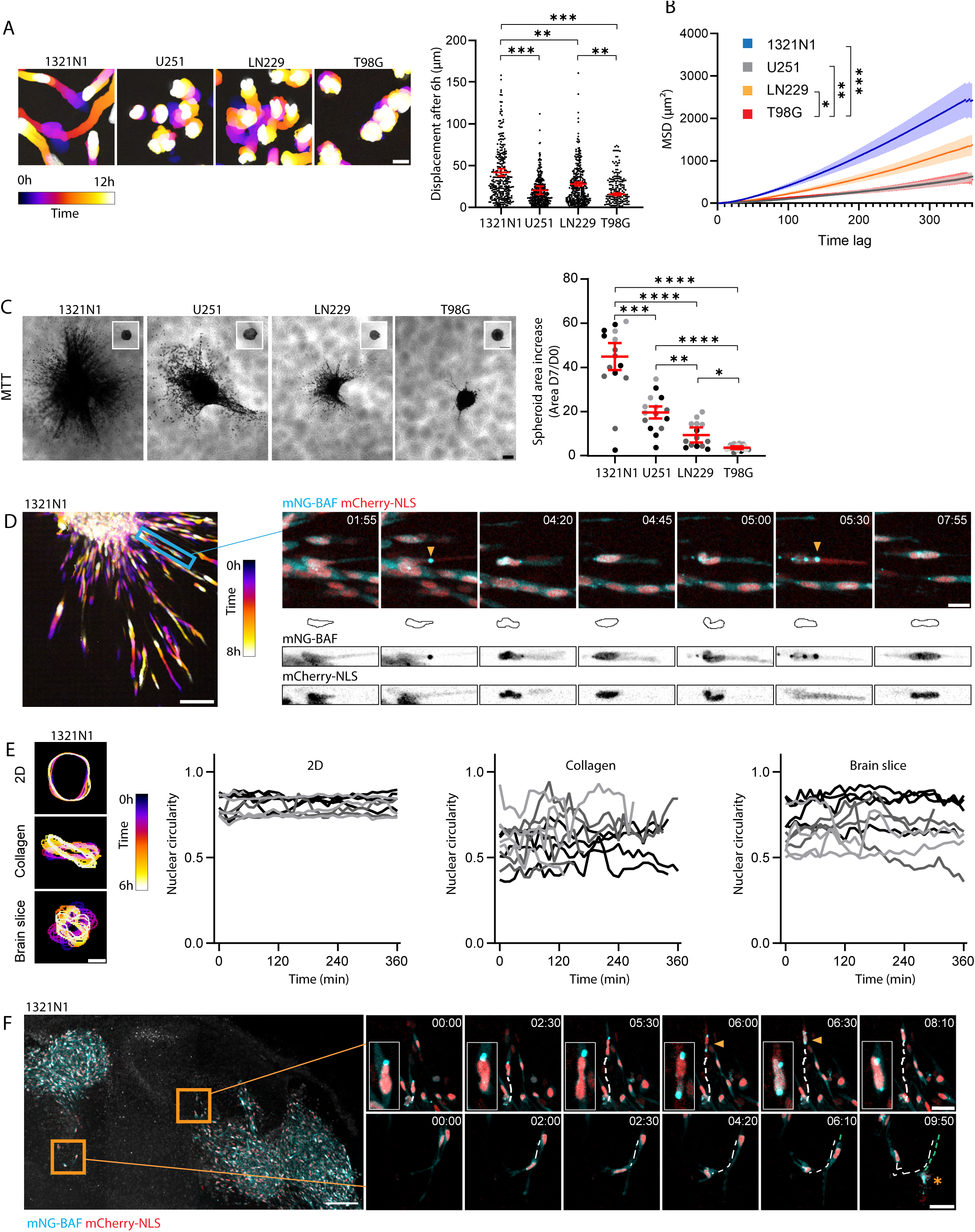
Invasion efficiency scales with nuclear mechano-resilience. **(A)** 1321N1 cells show higher directional motility than U251 and T98G, which remain more stationary. Temporally color-coded images of GBM cell lines migrating in 2D over a 12h time span. Scale bar, 25 µm. Quantification shows the net displacement of cells after 6h. Error bars represent the means ± SD of 3 replicates. n= 307 (1321N1), 370 (U251), 306 (LN229) and 171 cells (T98G). One-way ANOVA with Holm-Sidák’s multiple comparison’s test on means from each replicate. 1321N1 vs U251 (p=0.0004), 1321N1 vs LN229 (p=0.0054), 1321N1 vs T98G (p=0.0001), U251 vs LN229 (p=0.0688), U251 vs T98G (p=0.1337), LN229 vs T98G (p=0.0089); **(B)** Directional migration is high in 1321N1, and low in U251 and T98G, as shown by the slope of the mean squared displacement (MSD). Each line represents mean± 95%CI per cell line. Data from 3 independent replicates. n= 377 (1321N1), 463 (U251), 432 (LN229) and 207 cells (T98G). Per-track log-log slopes compared by mixed model, Tukey-adjusted. 1321N1 vs U251 (p=0.1238), 1321N1 vs LN229 (p=0.2345), 1321N1 vs T98G (p=0.0010), U251 vs LN229 (p=0.9603), U251 vs T98G (p=0.0290), LN229 vs T98G (p=0.0147); **(C)** Representative images of spheroids after 7 days of invasion into a collagen matrix, stained with MTT. Insets show the same spheroid immediately after collagen embedding at D0. Quantification shows the area increase after 7 days (D7), with each point representing a spheroid. Error bars represent mean ± SEM from at least 3 independent replicates. n= 15 spheroids (1321N1), 15 spheroids (U251), 14 spheroids (LN229) and 22 spheroids (T98G). Brown-Forsythe ANOVA test with Dunnett’s correction on spheroids. 1321N1 vs U251 (p=0.0007), 1321N1 vs LN229 (p<0.0001), 1321N1 vs T98G (p<0.0001), U251 vs LN229 (p=0.0045), U251 vs T98G (p<0.0001), LN229 vs T98G (p=0.011); **(D)** Temporally color-coded image of mNG-BAF_mCherry-NLS 1321N1 cells migrating from a spheroid into collagen at D1. Scale bar, 100µm. On the right, a timelapse of a nucleus is shown that undergoes significant nuclear deformations as well as NER (indicated by arrowheads) during invasion. Scale bar crop, 20µm; **(E)** Nuclei are elongated and deform more during invasion into a 3D collagen matrix or an organotypic brain slice than in a 2D culture. Left shows the contour changes of a nucleus (temporally color-coded) in 2D, or during invasion into collagen or a brain slice. Scale bar, 20µm. On the right the nuclear circularity is plotted as a function of time for multiple cells in each of these assays. n = 11 cells (2D), 12 cells (collagen), 11 cells (brain slice); **(F)** Still from mNG-BAF_mCherry-NLS 1321N1 after 5 days of invasion into an organotypic brain slice. During this process, they undergo significant deformations and even NERs as exemplified by the insets on the right (arrowhead), with apparent cell death indicated by and asterisk. Scale bar overview, 200 µm; scale bar crop, 50 µm.

To directly examine nuclear mechanics during invasion, we performed live cell imaging of 1321N1 spheroids during early 3D migration (D1) (Fig. 2D, Suppl. Fig. 2C, Suppl. Video 6-7). Compared to the stable ellipsoid nuclear shape witnessed during 2D migration, 3D migration was dominated by arrowhead-like nuclei (elongated with a sharply tapered leading edge) and accompanied by substantial dynamic nuclear deformations, indicating adaptation to the biophysical constraints of the ECM (Fig. 2D). This was reflected by a lower average nuclear circularity, and higher nuclear deformability (Fig. 2E, Suppl. Fig. 2D-F). These shape transitions often coincided with transient reduction in migration speed. Importantly, events of constricted migration were occasionally accompanied by NER at the leading (or lagging) edge of nuclei, indicative of excessive mechanical nuclear stress during 3D migration, even in the mechano-resilient 1321N1 cell line (Fig. 2D, arrowheads).

Since collagen-based 3D invasion models lack cellular, metabolic, and ECM complexity of the brain, we sought to confirm these observations in a more physiologically relevant context. We therefore transplanted GBM spheroids onto organotypic brain slices derived from P8 mouse brains. 1321N1-derived spheroids displayed prominent invasion and formed transient long cellular protrusions (of up to 120 µm) akin to the microtubes reported in GBM patient tissue^7^ (Fig. 2F, Suppl. Video 8). Importantly, 1321N1 cells invading into this complex live brain tissue model exhibited nuclear deformation and NER frequency comparable to those observed in collagen matrices (Fig. 2E, F, Suppl. Video 9-10). These results validate collagen-based 3D invasion assays as a model for GBM invasion and highlight that biophysical constraints imposed by the microenvironment impart extensive mechanical stress onto GBM cell nuclei, arguing that nuclear mechano-resilience is a crucial factor for productive invasion.

### Proximity proteomics identifies a NE-localized hub associated with invasive GBM

Given the observed heterogeneity in NE markers and relation between nuclear mechano-resilience and invasive capacity in GBM cell lines (Figs. 1F, 1G, 2C), we asked whether differences in NE composition underlie these phenotypes. We therefore generated NE proteome profiles of invasive (1321N1 and, to a lesser extent, LN229) compared to non-invasive (T98G) GBM cell lines. Transgenic 1321N1, LN229, and T98G cells were engineered to express low sub-endogenous levels of the NE marker lamin B1 fused to TurboID^33^, alongside cell lines expressing TurboID-fused Histone H2B as a subtractive chromatin control (Fig. 3A, B). Addition of biotin to the medium induced proximity-dependent biotinylation of proteins near the TurboID-fusions, after which biotinylated proteins were purified and analysed via label-free quantitative LC-MS/MS (Fig. 3A). Following quality control and comparison to parental cells lacking TurboID-fusions (>10-fold over parent), we identified proteins strongly enriched (>4-fold) at the NE relative to chromatin (Fig. 3A; Suppl. Table 1; Materials and methods). The composite NE proteome comprised 152 proteins, of which 42 (27.6%) were shared across all three cell lines (Suppl. Fig. 3A). Enriched Gene Ontology (GO) terms among the shared proteins included “nuclear envelope” (23.2 fold enrichment, *P* = 3.40E-26; GO:0005635), “nuclear organization” (41.2 fold, *P* = 2.97E-14; GO:0006997) and “protein localization to the nucleus” (27.1 fold, *P* = 1.12E-11; GO:0034504), supporting the specificity of the dataset (Fig. 3C). To identify invasion-associated NE components, we filtered for proteins significantly enriched (>2 fold; p<0.05) in the NE proteome of the highly invasive 1321N1 and intermediately invasive LN229 cells compared to the non-invasive T98G cells (Fig. 3C). This yielded nine proteins common to the invasive lines, with the GO term “nuclear migration” (>100 fold enriched, P = 2.70E-06; GO:0007097) being most prominent. Functional clustering (STRING) revealed an interconnected hub centred on the nuclear lamina, the nuclear pore complex (NPC), and the linker of nucleus and cytoskeleton (LINC) complex (Fig. 3D). Together, these results identified a NE-associated protein hub linked with invasive behaviour in GBM cells.

**Figure 3.**
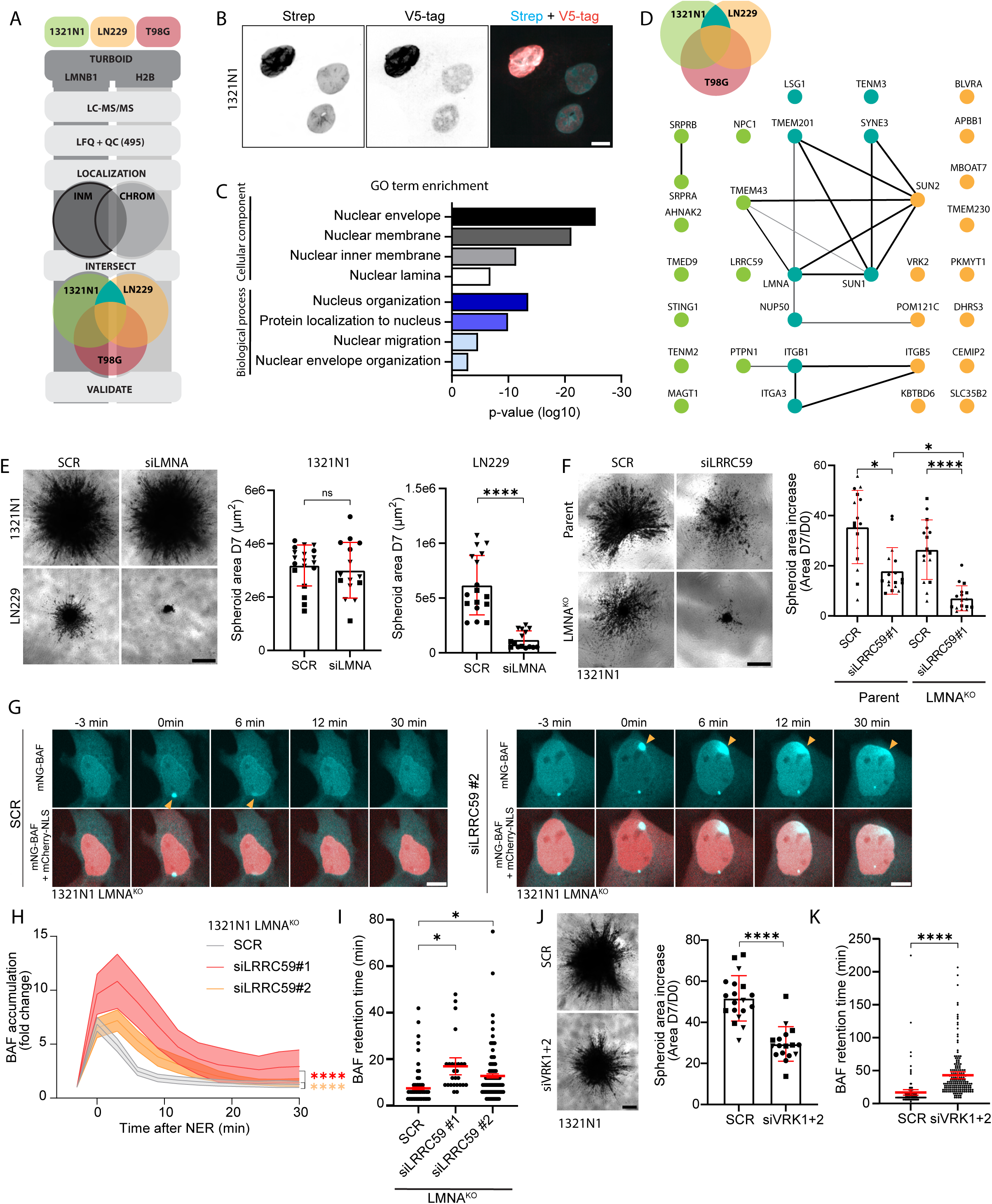
Proximity proteomics identifies a NE hub associated with invasive GBM. **(A)** Schematic pipeline for MS/MS data analysis; **(B)** IF staining shows low levels of V5-TurboID-LMNB1 in 1321N1 cells is enough to specifically biotinylate proteins at the NE. Scale bar 10µm; **(C)** GO-term annotation of overrepresented cellular components (greys) and biological processes (blue) from the protein set commonly found in all 3 cell lines at the NE. Bars represent Bonferroni-corrected Fisher’s exact test p-values (log10) and colour scaling represent protein counts; **(D)** Cytoscape clustering shows proteins that are specifically enriched at the NE of 1321N1 (green), LN229 (yellow) or 1321N1 and LN229 (turquoise); **(E)** Lamin A/C depletion abolishes invasion in LN229 cells, but has no effect on 1321N1. Representative images of spheroids after 7 days of invasion into a collagen matrix, stained with MTT. Scale bar, 500µm. Quantification shows the total spheroid area at D7 for 1321N1 or LN229. Bars represent mean ± SD. Data from 3 independent replicates. n= 19 spheroids (1321N1-SCR), 15 spheroids (1321N1-siLMNA), 17 spheroids (LN229-SCR) and 15 spheroids (LN229-siLMNA), Mann Whitney test on spheroids. 1321N1 (p=0.5836), LN229 (p<0.0001); **(F)** LRRC59 reduces invasiveness into collagen of 1321N1 cells, especially in LMNA^KO^ cells. Representative images of spheroids after 5 days of invasion into a collagen matrix, stained with MTT. Scale bar, 500um. Bars represent mean ± SD. Data from 4 independent replicates. n= 16 spheroids (parent-SCR), 17 spheroids (parent-siLRRC59#1), 16 spheroids (LMNA^KO^-SCR) and 17 spheroids (LMNA^KO^-siLRRC59#1). Kruskal-Wallis with Dunn’s correction on spheroids. Parent-SCR vs parent-siLRRC59#1 (p=0.03), LMNA^KO^-SCR vs LMNA^KO^-siLRRC59#1 (p<0.0001), parent-SCR vs LMNA^KO^-SCR (p=0.8152), parent-siLRRC59#1 vs LMNA^KO^-siLRRC59#1 (p=0.0111); **(G)** More BAF is recruited to NE lesions and is retained longer after LRRC59 depletion. Stills from live-cell imaging of mNG-BAF_mCherry-NLS LMNA^KO^ 1321N1 cells treated with SCR or LRRC59 siRNA. Scale bars, 10µm; **(H)** Quantification shows the fold-change of BAF intensity over time, normalized to the pre-rupture timepoint. Error bars represent mean ± 95%CI. n= 147 ruptures (LMNA^KO^-SCR), 28 ruptures (LMNA^KO^-siLRRC59#1), 84 ruptures (LMNA^KO^-siLRRC59#2). Statistics: Ordinary one-way ANOVA with Dunnett’s multiple comparisons test on the AUC. LMNA^KO^-SCR vs LMNA^KO^-siLRRC59#1 (p<0.0001), LMNA^KO^-SCR vs LMNA^KO^-siLRRC59#2 (p<0.0001); **(I)** BAF retention time per NER, defined as the first timepoint where the BAF intensity is reduced to <2.5-fold over the pre-rupture timepoint. Error bars represent means ± SEM from 3 independent replicates. n= 143 ruptures (LMNA^KO^-SCR), 26 ruptures (LMNA^KO^-siLRRC59#1), 83 ruptures (LMNA^KO^-siLRRC59#2). Kruskal-Wallis with Dunn’s correction on NERs. LMNA^KO^--SCR vs LMNA^KO^-siLRRC59#1 (p<0.0001), LMNA^KO^-SCR vs LMNA^KO^-siLRRC59#2 (p<0.0001); **(J)** VRK1+2 depletion reduces invasive capacity of 1321N1 cells in collagen. Representative images of spheroids after 7 days of invasion into a collagen matrix, stained with MTT. Scale bar, 500µm. Quantification shows the area increase after 7 days, with each point representing a spheroid. Error bars represent overall mean ± SD from spheroids. Data from 3 independent replicates. n= 19 (SCR), 17 (siVRK1+2). Unpaired t-test on spheroids (p<0.0001); **(K)** BAF is retained longer at rupture sites in mNG-BAF_mCherry-NLS LMNA^KO^ 1321N1 cells after siRNA-mediated VRK1+2 depletion. Manual quantification of BAF retention time per rupture. Error bars represent median. n= 114 ruptures (SCR), 183 ruptures (siVRK1+2). Mann Whitney test on ruptures (p<0.0001).

### The invasive behaviour of GBM cells is determined by modifiers of BAF dynamics

One of the shared invasion-enriched NE proteins was lamin A/C. Elevated lamin A/C levels have been repeatedly reported in GBM^23,26^. Interrogation of a published gene expression dataset (Rembrandt) with GlioVis^34,35^ further confirmed elevated *LMNA* expression in high-grade glioma, with elevated expression associated with reduced patient survival (Suppl. Fig. 3B, D). Consistently, *LMNA* transcript levels were increased in GBM tissue relative to non-tumour controls^34,35^ (Suppl. Fig. 3C) and lamin A/C was enriched at the NE of invasive 1321N1 and LN229 cells compared with non-invasive T98G cells, echoing our earlier characterization of lamin abundance (Fig. 1F). To assess the functional relevance of lamin A/C for invasion, we performed collagen invasion assays following *LMNA* knockdown. Surprisingly, while lamin A/C depletion completely abolished invasion of LN229 cells, it did not affect the invasive capacity of 1321N1 cells (Fig. 3E). To rule out effects of incomplete or transient knockdown, we generated *LMNA* knockout (*LMNA^KO^*) 1321N1 clones via CRISPR/Cas9 genome editing (Suppl. Fig. 3E). *LMNA^KO^* clones exhibited increased NER rates, reduced proliferation and elevated baseline DNA damage, consistent with previously reported phenotypes^36,37^ (Suppl. Fig. 3F-H). Despite these defects, *LMNA^KO^* cells invaded collagen matrices similarly to *LMNA^WT^* controls (Suppl. Fig. 3I), indicating that high lamin A/C levels are not universally required for invasion in GBM. Instead, the differential dependence on lamin A/C between 1321N1 and LN229 suggested the presence of context-dependent modifiers that determine nuclear mechano-resilience during invasion. To pinpoint such factors, we explored our comparative NE proteomics and identified a restricted set of proteins differentially enriched (11) or depleted (13) at the NE of 1321N1 compared to LN229 (Fig. 3D). Among the 1321N1-enriched proteins, was Leucine-Rich Repeat-Containing protein 59 (LRRC59), a NE transmembrane protein we recently showed to regulate NE repair by controlling recruitment of the compartmentalization sensor LEMD2 to NE lesions^38^. Interestingly, *LRRC59* expression is elevated in GBM among most glioma subtypes and correlates with poor patient survival^34,35^ (Suppl. Fig. 3J-L), making it a prime target. LRRC59 depletion was sufficient to reduce 3D invasive capacity of 1321N1 cells, and - more importantly - completely abrogated invasion in 1321N1 *LMNA^KO^* cells (Fig. 3F), indicative of a tight interplay between LRRC59 and lamin A/C to enable invasion. To investigate whether the LRRC59-Lamin A/C network dependency represented a broader determinant of GBM invasion, we extended our experiments to two additional GBM cell lines, U251 and U-87 MG. Importantly, co-depletion of lamin A/C and LRRC59 severely blunted invasion of both U251 or U-87 MG spheroids (Suppl. Fig. 3M, N). While U251 invasion displayed stronger reliance on Lamin A/C (akin to LN229), U-87 MG invasion was significantly affected by LRRC59 depletion alone (similar to 1321N1 cells). Despite differential dependencies, these findings argue for conserved reliance on the LRRC59-lamin A/C axis for invasion between GBM cells.

Considering the high baseline NER prevalence in *LMNA^KO^* 1321N1 cells (Suppl. Fig. 3F) and the role of LRRC59 in regulating LEMD2 mobilization at NE lesions upon NER^38^, we tested whether LRRC59 modulated NE repair. Live cell imaging of 1321N1 mNG-BAF mCherry-NLS cells showed that LRRC59 depletion resulted in enlarged and more persistent recruitment of BAF to NE lesions, both in *LMNA^WT^* (Suppl. Fig. 3O) and *LMNA^KO^* cells (Fig. 3G-I, Suppl. Video 11), consistent with impaired NE repair complex resolution^38^. This suggests that LRRC59 supports invasion, at least in part, through its action on promoting BAF-controlled NE repair. Lamin A/C and the LRRC59-interactor LEMD2 both bind BAF to tether the NE to chromatin^39^, whereas phosphorylation of BAF by the Vaccinia-Related kinases VRK1 and VRK2 promotes its release. Interestingly, we found that VRK2 was also specifically enriched at the NE of LN229 cells (Fig. 3D), raising the possibility that VRK-mediated regulation of BAF provides complementary input to invasive behaviour. As there is known functional redundancy between the two VRK enzymes^40^, we depleted both kinases in 1321N1 cells and observed reduced collagen invasion (Fig. 3J), as well as increased BAF retention at NE lesions (Fig. 3K). Thus, our data identify a functional NE module composed of lamin A/C, LRRC59, and VRKs that converges on the regulation of BAF to support GBM invasion.

### Invasive behaviour is reduced by BAF dysfunction

Given that our proximity proteomics analysis pointed to a BAF-centred node supporting GBM invasion, we next tested whether BAF itself is required for invasion. Depletion of BAF in 1321N1 cells completely abolished their ability to invade 3D collagen matrices (Fig. 4A-C, Suppl. Fig. 4A, B). This phenotype was specific, as it was rescued by expression of an siRNA-resistant mEOS4b-fused BAF^WT^ allele (Fig. 4B, C). Similarly, BAF depletion significantly impaired invasion in U251 cells and U-87 MG cells comparable to co-depletion of LMNA and LRRC59 (Suppl. Fig. 4D-H), suggesting that functional BAF is a universal requirement for proficient GBM invasion.

**Figure 4.**
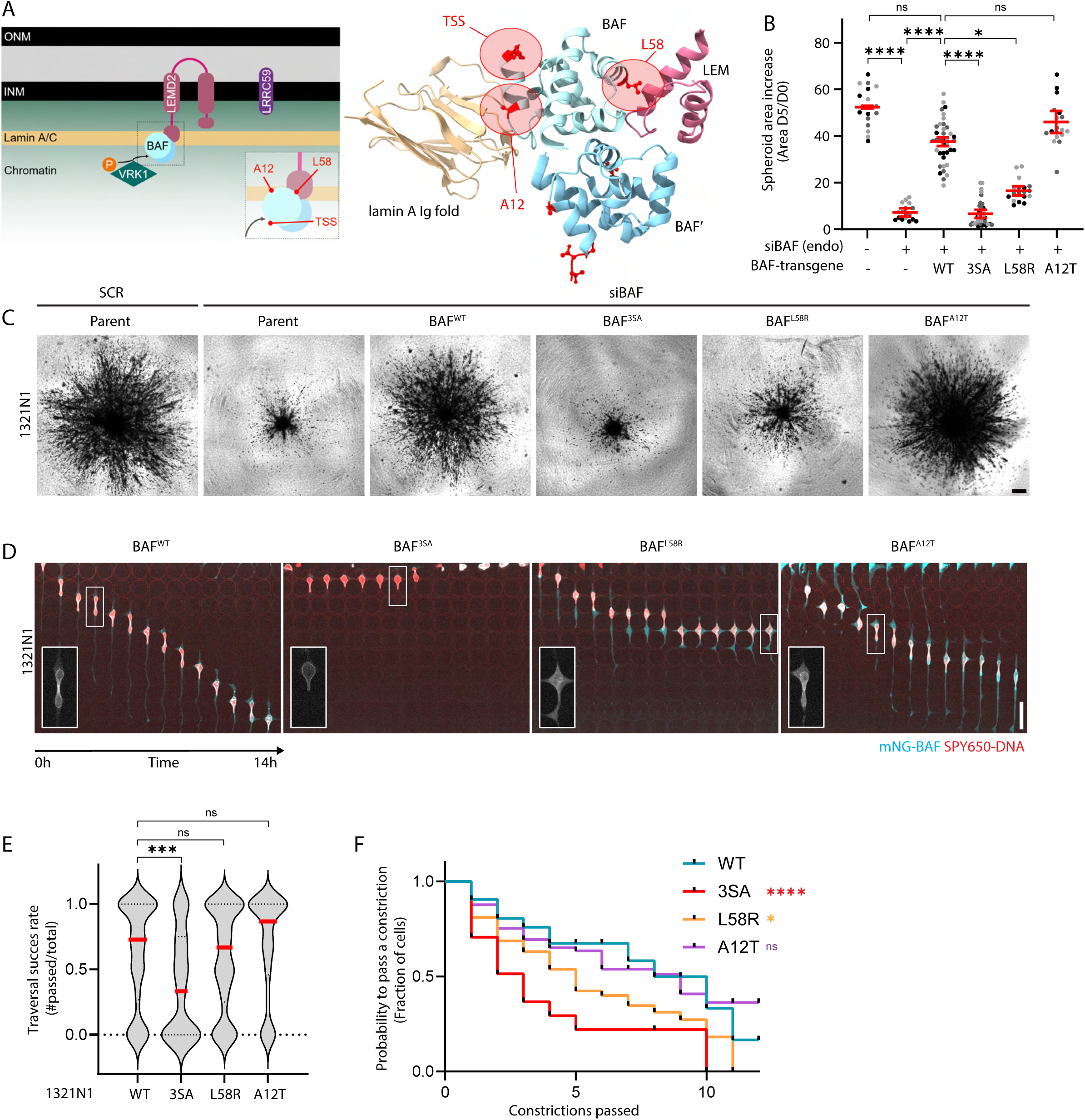
Invasive behaviour is reduced by BAF dysfunction. **(A)** On the left, a schematic overview of BAF and its interaction partners. On the right, AlphaFold modelling of a BAF dimer and its interactions with the Ig-fold of lamin A/C and the LEM-domain of Emerin. Amino acids where mutations were introduced to generate BAF mutant cell lines are indicated in red. **(B)** BAF depletion and mutation (BAF^3SA^ and BAF^L58R^) reduce invasiveness. Quantification shows the area increase after 5 days, with each point representing a spheroid. Error bars represent mean ± SEM from at least 3 replicates (6 replicates for WT-BAF_siBAF and 3SA-BAF_siBAF, 3 replicates for all other conditions). n=17 (Parent-SCR), 17 (parent-siBAF), 17 (WT-BAF_SCR), 38 (WT-BAF_siBAF), 35 (3SA-BAF_siBAF), 18 (L58R-BAF_siBAF) and 18 spheroids (A12T-BAF_siBAF). Kruskal-Wallis with Dunn’s correction on spheroids. Parent-SCR vs parent-siBAF (p<0.0001), parent-SCR vs WT-BAF_siBAF (p>0.9999), parent-siBAF vs WT-BAF_siBAF (p<0.0001), WT-BAF_SCR vs WT-BAF_siBAF (p=0.1324), WT-BAF_siBAF vs 3SA-BAF_siBAF (p<0.0001), WT-BAF_siBAF vs L58R-BAF_siBAF (p=0.0459), WT-BAF_siBAF vs A12T-BAF_siBAF (p>0.999), WT-BAF_siBAF vs parent-SCR (p=0.1781); **(C)** Representative images of 1321N1 spheroids after 5 days of invasion into a collagen matrix, with or without mEOS-BAF-transgene. Scale bar, 250 µm. **(D)** BAF mutation (BAF^3SA^ and BAF^L58R^) reduces invasiveness in a pillar forest with 2 µm constrictions. Representative images from 1321N1 BAF mutant cells migrating into a pillar forest (2µm constrictions). Scale bar, 50 µm. **(E)** BAF^3SA^ cells have a significantly lower traversal success rate, compared to BAF^WT^ cells. Violin plots, with indication of median and quartiles. Data from at least 3 independent replicates (4 for BAF^WT^ and BAF^L58R^ ; 3 for BAF^3SA^ and BAF^A12T^). n=153 (BAF^WT^), 65 (BAF^3SA^), 154 (BAF^L58R^) and 156 (BAF^A12T^). Kruskal-Wallis with Dunn’s correction on cells. BAF^WT^ vs BAF^3SA^ (p =0.0002), BAF^WT^ vs BAF^L58R^ (p>0.9999), BAF^WT^ vs BAF^A12T^ (p=0.3886). **(F)** The probability of passing consecutive constrictions is lower in BAF^3SA^ and BAF^L58R^ cells compared to BAF^WT^ cells. The curves represent the fraction of cells able to pass a constriction in relation to the number of constrictions already passed. Data from 3 independent replicates. n=73 (BAF^WT^), 34 (BAF^3SA^), 74 (BAF^L58R^) and 89 (BAF^A12T^). Log-rank test with Bonferroni-adjusted threshold= 0.0167: BAF^WT^ vs BAF^3SA^ (p <0.0001), BAF^WT^ vs BAF^L58R^ (p =0.0075), BAF^WT^ vs BAF^A12T^ (p=0.6258).

To dissect the underlying regulatory interactions, we generated 1321N1 cell lines stably expressing mEOS4b-fused BAF mutants selectively defective in binding lamin A/C (BAF^A12T^) or LEM domain proteins such as LEMD2 (BAF^L58R^) or carrying mutations in BAF N-terminal phosphorylation sites (TSS) that mimic VRK1/2 inactivation (BAF^3SA^) (Fig. 4A). All BAF mutants were expressed at comparable levels (Suppl. Fig. 4C). Rescue experiments revealed that BAF^3SA^, and to a lesser extent BAF^L58R^, failed to restore the invasive capacity following depletion of endogenous BAF (Fig. 4B). In contrast, the lamin A/C-binding deficient mutant BAF^A12T^ fully rescued invasion capacity, consistent with our findings on lamin A/C loss in 1321N1 cells (Fig. 4B, C, 3E). To validate our observations, we used an orthogonal pillar forest assay in which cells undergo confined migration through 2 µm constrictions between PDMS pillars (Fig. 4D, Suppl. Video 12). In line with the collagen invasion results, BAF^3SA^ mutant cells were strongly impaired in their ability to enter and traverse constrictions, reducing the confinement-traversal success rate relative to BAF^WT^ cells (Fig. 4D-F). In contrast, BAF^A12T^ cells retained migratory capacity comparable to BAF^WT^ (Fig. 4D-F). While the overall traversal success rate of BAF^L58R^ cells was not significantly different from BAF^WT^ cells either, these cells frequently stalled after passing a few constrictions within the pillar array. Accordingly, the probability of traversing consecutive constrictions declined much more rapidly for BAF^L58R^ cells than for BAF^WT^ or BAF^A12T^ cells, indicating that BAF^L58R^ cells display invasive exhaustion upon repeated confinement challenges (Fig. 4F). Together, these results across multiple models show that perturbation of BAF phosphorylation and LEM-domain interactions strongly impair GBM invasive behaviour.

### Controlled BAF turnover at the NE governs nuclear resilience during GBM invasion

Both pillar forest and 3D collagen invasion assays highlighted that BAF^WT^ accumulated at the NE specifically at nuclear constriction sites (Fig. 5A, B, Suppl. Video 13). This local enrichment was independent of NER incidence, as no concurrent leakage of mCherry-NLS occurred (Fig. 5A), raising the possibility that dynamic BAF enrichment at the NE contributes to invasion beyond its established role in NE repair. We therefore investigated how the molecular interactions identified above regulate BAF association with the NE under steady-state conditions. BAF^3SA^ localized almost exclusively to the NE, a phenotype that was recapitulated by VRK1/2 co-depletion (Fig. 5C, D, Suppl. Fig. 5A). Conversely, both BAF^L58R^ and BAF^A12T^ exhibited reduced NE localization (Fig. 5C). Similarly, LRRC59 or lamin A/C depletion each reduced BAF enrichment at the NE, while their combined depletion further diminished association with the NE (Fig. 5E, Suppl. Fig. 5B). These findings indicate that lamin A/C and LRRC59 cooperatively regulate BAF association with the NE not only during NE repair, but also at the intact NE. Based on our previous work^38^, we hypothesized that LRRC59 regulates BAF through its association with LEMD2. Consistent with this hypothesis, LRRC59 depletion did not further reduce the NE localization of the LEMD2-binding-deficient BAF^L58R^ mutant (Fig. 5F, Suppl. Fig. 5C, D). In contrast, lamin A/C depletion further reduced BAF^L58R^ NE enrichment, mirroring the effect of LRRC59 depletion on BAF^WT^ localization in *LMNA^KO^* cells (Fig. 5F, Suppl. Fig. 5C, D). Moreover, LEMD2 depletion phenocopied *LRRC59* knockdown in 3D collagen invasion assays, and their combined depletion produced no additive effect (Fig. 5G). Together, these findings support the existence of a common pathway through which LRRC59 and LEMD2 regulate BAF function.

**Figure 5.**
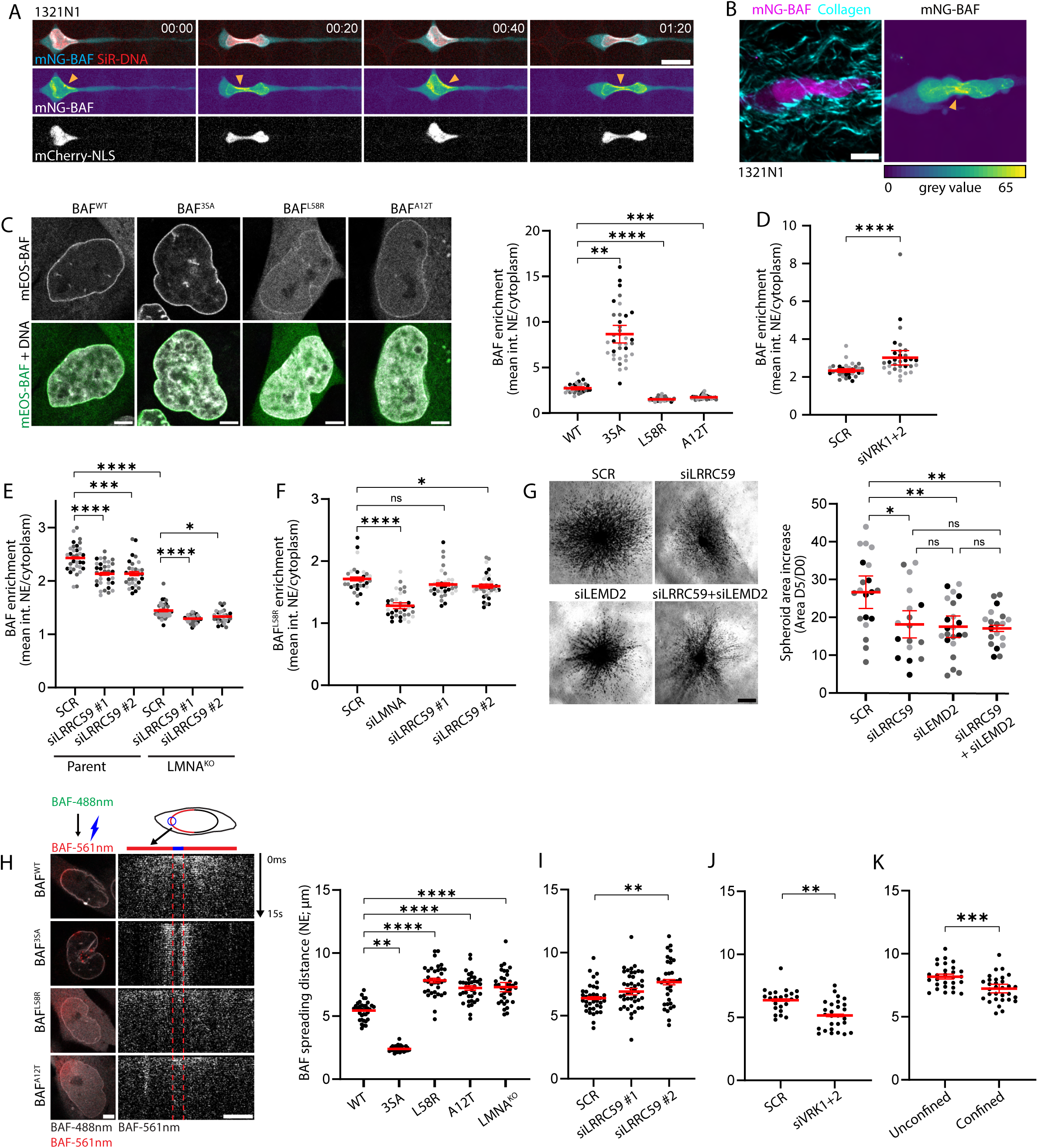
Controlled BAF turnover determines GBM invasiveness. **(A)** Stills from live cell imaging of 1321N1 mNG-BAF mCherry-NLS cells migrating through a pillar forest with 2µm constrictions. mNG-BAF often localizes dynamically to the constriction sites. Scale bar, 20µm. **(B)** Image of a 1321N1 mNG-BAF mCherry-NLS cell invading into a collagen matrix. Collagen fibers are visualized using SHG imaging. Scale bar, 10µm. **(C)** The BAF^3SA^ mutant leads to increased BAF enrichment at the NE, while the BAF^L58R^ and BAF^A12T^ mutant cause more diffuse BAF localization compared to BAF^WT^. Stills from live 1321N1 cells transduced with mEOS-BAF^WT^, mEOS-BAF^3SA^, mEOS-BAF^L58R^ or mEOS-BAF^A12T^, stained with SPY650-DNA, after siRNA-mediated depletion of endogenous BAF. Scale bars, 5µm. Quantification on the right shows the ratio of the mean BAF intensity at the NE over the mean BAF intensity in the cytoplasm. Error bars represent mean ± SEM from 3 independent replicates, with each point representing one cell. n= 27 (WT), 36 (3SA), 28 (L58R), 36 cells (A12T). Kruskal-Wallis with Dunn’s correction on cells. WT vs 3SA (p=0.0018), WT vs L58R (p<0.0001), WT vs A12T (p=0.0003); **(D)** VRK1+2 depletion leads to increased BAF enrichment at the NE. Quantification like C. Error bars represent mean ± SEM from 3 independent replicates, with each point representing one cell. n= 33 (SCR) and 31 cells (siVRK1+2). Mann-Whitney test on cells (p <0.0001); **(E)** LRRC59 and LMNA depletion lead to decreased BAF enrichment at the NE. Quantification like C. Error bars represent mean ± SEM from 3 independent replicates, with each point representing one cell. n= 33 (parent-SCR), 33 (parent-siLRRC59#1), 31 (parent-siLRRC59#2), 34 (LMNA^KO^-SCR) and 32 (LMNA^KO^-siLRRC59#1) and 29 cells (LMNA^KO^-siLRRC59#1). Brown-Forsythe ANOVA test with Dunnett’s correction on cells. Parent-SCR vs parent-siLRRC59#1 (p<0.0001), parent-SCR vs parent-siLRRC59#2 (p=0.0003), LMNA^KO^-SCR vs LMNA^KO^-siLRRC59#1 (p<0.0001), LMNA^KO^-SCR vs LMNA^KO^-siLRRC59#2 (p=0.0127), parent-SCR vs LMNA^KO^-SCR (p<0.0001), parent-siLRRC59#1 vs LMNA^KO^-siLRRC59#1 (p<0.0001), parent-siLRRC59#2 vs LMNA^KO^-siLRRC59#2 (p<0.0001), parent-siLRRC59#1 vs parent-siLRRC59#2 (p>0.9999), LMNA^KO^-siLRRC59#1 vs LMNA^KO^-siLRRC59#2 (p=0.6665); **(F)** Lamin A/C depletion leads to further decrease of BAF at the NE in L58R cells, LRRC59 depletion does not. Endogenous BAF was depleted with siRNA. Quantification like C. Error bars represent mean ± SEM from 3 independent replicates, with each point representing one cell. n= 34 (SCR), 35 (siLMNA), 34 (siLRRC59#1) and 35 cells (siLRRC59#2). Ordinary one-way ANOVA test with Dunnett’s correction on cells. SCR vs LMNA (p<0.0001), SCR vs siLRRC59#1 (p=0.2008), SCR vs siLRRC59#4 (p=0.0463); **(G)** LEMD2 depletion and LRRC59 depletion both decrease invasion into collagen. Representative images of 1321N1 spheroids after 5 days of invasion into collagen, stained with MTT. Scale bar, 500µm. Quantification shows area increase after 5 days, with each point representing a spheroid. Error bars represent mean ± SEM from 3 independent replicates. n= 20 (SCR), 17 (siLRRC59), 22 (siLEMD2), 19 spheroids (siLRRC59+siLEMD2). Ordinary one-way ANOVA test with Tukey correction. SCR vs siLRRC59 (p=0.0137), SCR vs siLEMD2 (p=0.0015), SCR vs siLEMD2 + siLRRC59 (p=0.0027), siLRRC59 vs siLEMD2 (p=0.9617), siLRRC59 vs siLEMD2 + siLRRC59 (p=0.974), siLEMD2 vs siLEMD2 + siLRRC59 (>0.9999); **(H)** The mobility of BAF^L58R^ and to a lesser extent, BAF^A12T^ is increased after photoconversion compared to BAF^WT^. BAF^WT^ accelerates too in LMNA^KO^ cells. Disruption of phosphorylation in the BAF^3SA^ mutant decreases BAF mobility. Endogenous BAF was depleted via siRNA-mediated knockdown. The stills on the left show the first frame after photoconversion, with photoconverted mEOS-BAF in red and total mEOS-BAF in grey. On the right, a kymograph of the NE around the photoconversion ROI (straightened) that shows the spreading of photoconverted BAF along the NE through time. Quantification shows the distance to where BAF has spread along the NE at the second frame after photoconversion (∼1sec), with each point representing a cell. Error bars represent mean ± SEM from 3 independent replicates. n= 35 (WT), 35 (3SA), 35 (L58R), 37 (A12T) and 36 cells (LMNA^KO^). Kruskal-Wallis with Dunn’s correction on cells. BAF^WT^ vs BAF^3SA^ (p=0.002), BAF^WT^ vs BAF^L58R^ (p<0.0001), BAF^WT^ vs BAF^A12T^ (p<0.0001), BAF^WT^ vs BAF^WT^-LMNA^KO^ (p<0.0001); **(I)** LRRC59 depletion increases BAF mobility in mEOS-BAF^WT^ cells at the NE. Quantification like H. Error bars represent mean ± SEM from 3 independent replicates. n= 36 (SCR), 43 (siLRRC59#1) and 34 cells (siLRRC59#2). Ordinary one-way ANOVA test with Dunnett’s correction on cells. SCR vs. siLRRC59#1 (p=0.11), SCR vs siLRRC59#2 (p=0.001); **(J)** VRK depletion restricts BAF mobility in mEOS-BAF^WT^ cells at the NE. Quantification like H. Error bars represent mean ± SEM from 2 independent replicates. n= 24 (SCR), 27 (siVRK1+2). Unpaired t-test on cells (p=0.0001). **(K)** Mechanical confinement reduces BAF mobility in mEOS-BAF^WT^ cells at the NE. Quantification like H. Error bars represent mean ± SEM from 3 independent replicates. n= 28 (unconfined), 31 (confined). Unpaired t-test on cells (p=0.0004).

While these data underscore the central importance of BAF for GBM invasion, they also show that overall BAF enrichment at the NE is not, by itself, the critical determinant of invasiveness. Instead, we reasoned that the dynamic turnover of BAF at the NE-chromatin interface is crucial to balance nuclear stiffness with elasticity required for confined migration. To test this, we performed photoconversion experiments with siRNA-resistant mEOS4B-tagged BAF alleles, under conditions where endogenous BAF was depleted to avoid confounding effects due to heterodimerization artefacts. A strictly defined NE-associated BAF region was photoconverted and the subsequent spreading of photoconverted BAF was tracked (Fig. 5H, Suppl. Fig. 5E, Suppl. Video 14). Using the spreading distance along the NE or within the nucleoplasm one second after photoconversion as a measure for BAF diffusion, we observed pronounced differences in mobility between alleles (Fig. 5H, Suppl. Fig. 5E, Suppl. Video 14). Disrupting LEM-domain interactions (BAF^L58R^) increased BAF mobility, while a weaker effect was observed upon disruption of lamin A/C binding (BAF^A12T^) (Fig. 5H). Importantly, these phenotypes were mirrored by depletion of LRRC59 or lamin A/C, with LRRC59 depletion producing the strongest acceleration (Fig. 5H, I). In further support of common action of LRRC59 and LEMD2, LRRC59 depletion did not affect the dynamics of the LEMD2-binding defective BAF^L58R^ allele, whereas lamin A/C depletion caused further hypermobilization of BAF^L58R^ (Suppl. Fig. 5F). In contrast, preventing BAF phosphorylation – either using the non-phosphorylatable mEOS4B-BAF^3SA^ mutant or by co-depletion of VRK1 and VRK2 – markedly reduced BAF turnover at the NE and within the nucleoplasm (Fig. 5H, 5J, Suppl. Fig. 5G). To directly test whether BAF mobility was affected by mechanical force, we finally compared its spreading along the NE with and without acute application (minutes) of cellular confinement to 4µm height. This revealed that cells experiencing acute confinement display reduced mobility of NE-associated BAF^WT^ (Fig. 5K, Suppl. Video 15), supporting a BAF’s mechanoresponsive behaviour. Together, these results indicate that GBM invasion depends on balanced and mechano-adaptive BAF mobility at the NE-chromatin interface, with both excessive immobilization and hypermobility impairing invasive behaviour.

### BAF mobility controls nuclear stiffness during invasion

To understand how BAF mobility impacts invasion at a cellular level, we examined nuclear dynamics during early collagen matrix invasion (D0). Invading 1321N1 BAF^WT^ cells predominantly adopted ellipsoid or arrowhead-like nuclear shapes, undergoing elastic deformations to navigate micrometre scale constrictions (Fig. 6A, Fig. 2D, E, Suppl. Video 13). In contrast, cells expressing BAF^3SA^ displayed more rigid, circular nuclei, that lacked the elastic deformability characteristic of efficient invasion (Fig. 6A-C, Suppl. Video 16). The BAF^A12T^ mutation did not affect nuclear dynamics parameters, consistent with preserved invasion and the non-essential role of lamin A/C for this process in 1321N1 cells (Fig. 6A-C, Suppl. Video 16). While BAF^L58R^ nuclei were more circular than BAF^WT^, they did not show a significant change in nuclear deformability during early D0 collagen invasion (Fig. 6A-C, Suppl. Video 16). However, by D5 of invasion, nuclear deformability of BAF^L58R^ nuclei had significantly decreased compared to BAF^WT^ nuclei and overall invasion length and directionality became significantly impaired (Fig. 6D-F). These data resembled our observation of invasive exhaustion of BAF^L58R^ cells in pillar forests, suggesting that the impact on nuclear dynamics accrues as these cells are exposed to prolonged mechanical strain (Fig. 6D, E). Similarly, LRRC59-depleted cells displayed more rounded and less deformable nuclei, an effect that was further accentuated in LMNA^KO^ cells (Fig. 6G, H, Suppl. Fig. 6A, B, Suppl. Video 17). This reduced deformability upon LRRC59 depletion corresponded with a pronounced decrease in overall invasion length and directionality, particularly in *LMNA^KO^* backgrounds (Fig. 6I, J, Suppl. Fig. 6A-D, Suppl. Video 17). Consistent with the BAF^3SA^ phenotype, VRK1/2 depletion also resulted in more circular nuclei (Fig. 6K, Suppl. Fig. 6E). In some instances, nuclei still deformed to traverse through constrictions, but underwent NER, culminating in futile migration cycles with repetitive NER events (Suppl. Fig. 6F, Suppl. Video 18). Together, these observations indicate that precise regulation of BAF residence at the NE controls nuclear shape and deformability necessary for competent invasion.

**Figure 6.**
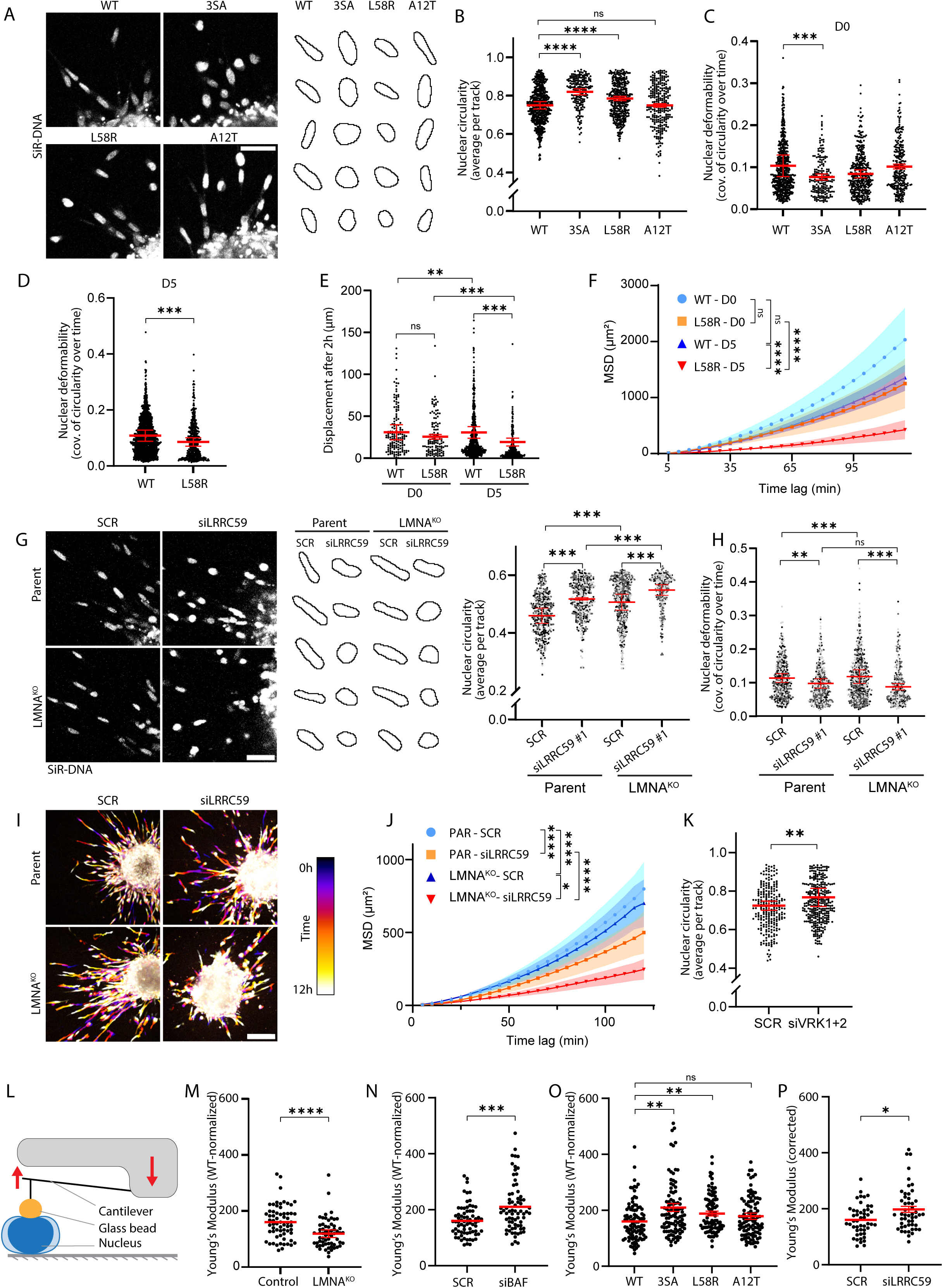
BAF mobility controls nuclear stiffness during invasion. **(A)** Changes in BAF mobility reduce nuclear deformability. Stills from live cell imaging of mEOS4b-BAF rescue cell lines (1321N1) at D0 of collagen invasion. Endogenous BAF was depleted via siRNA-mediated knockdown and nuclei were counterstained with SiR-DNA. Scale bar, 50µm. On the right, nuclear contours of invading cells are depicted; **(B)** Nuclear circularity is increased in BAF^3SA^ and BAF^L58R^ cells compared to BAF^WT^ cells, but not in BAF^A12T^ cells at D0 of invasion into collagen. Each point represents the average circularity per track. Error bars represent mean ± SD from 3 (BAF^3SA^ and BAF^A12T^), 5 (BAF^L58R^) or 6 (BAF^WT^) independent replicates. n= 589 (BAF^WT^), 194 cells (BAF^3SA^), 385 (BAF^L58R^) and 264 tracks (BAF^A12T^). Linear mixed model with biological replicates as nested variable, with Tukey correction. BAF^WT^ vs BAF^3SA^ (p<0.0001), BAF^WT^ vs BAF^L58R^ (p<0.0001), BAF^WT^ vs BAF^A12T^ (p=0.9999); **(C)** BAF^3SA^ nuclei have a reduced deformability compared to BAF^WT^ nuclei during collagen invasion at D0. Quantified as the covariance of circularity per track. Error bars represent mean ± SD from 3 (BAF^3SA^ and BAF^A12T^), 5 (BAF^L58R^) or 6 (BAF^WT^) independent replicates. n= 589 (BAF^WT^), 194 cells (BAF^3SA^), 385 (BAF^L58R^) and 264 tracks (BAF^A12T^). Linear mixed model with biological replicates as nested variable, with Tukey correction. BAF^WT^ vs BAF^3SA^ (p<0.001), BAF^WT^ vs BAF^L58R^ (p=0.1483), BAF^WT^ vs BAF^A12T^ (p=0.9971); **(D)** At D5 of invasion into collagen, BAF^L58R^ nuclei have a significantly lower deformability than BAF^WT^ nuclei. Error bars represent mean ± SD from 3 independent replicates. n= 1468 (BAF^WT^) and 479 tracks (BAF^L58R^). Linear mixed model with biological replicates as nested variable, with Tukey correction (p<0.0001); **(E)** Differences in displacement in 2h between BAF^WT^ and BAF^L58R^ nuclei are not present at D0 of collagen invasion but emerge at D5. Each point represents a track. Error bars represent mean ± SD from 3 independent replicates. n= 148 cells (BAF^WT^ – D0), 119 (BAF^L58R^ – D0), 783 (BAF^WT^ – D5) and 302 cells (BAF^L58R^ – D5). Linear mixed model with biological replicates as nested variable, with Tukey correction. BAF^WT^ – D0 vs BAF^L58R^ – D0 (p=0.2349), BAF^WT^ – D0 vs BAF^WT^ – D5 (p=0.0043), BAF^WT^ – D5 vs BAF^L58R^ – D5 (p<0.001), BAF^L58R^ – D0 vs BAF^L58R^ – D5 (p<0.001); **(F)** BAF^L58R^ nuclei at D5 of collagen invasion show less directional migration than BAF^WT^ nuclei. Each line represents mean± 95%CI per condition. Data from 3 independent replicates. n= 122 cells (BAF^WT^ – D0), 104 (BAF^L58R^ – D0), 641 (BAF^WT^ – D5) and 264 cells (BAF^L58R^ – D5). Per-track log-log slopes compared by mixed model, BH-adjusted contrasts. BAF^WT^ – D0 vs BAF^L58R^ – D0 (p=0.2548), BAF^WT^ – D0 vs BAF^WT^ – D5 (p=0.2174), BAF^WT^ – D5 vs BAF^L58R^ – D5 (p<0.0001), BAF^L58R^ – D0 vs BAF^L58R^ – D5 (p<0.0001); **(G)** Depletion of LRRC59 increases nuclear circularity in 1321N1 cells, which is even more exaggerated in LMNA^KO^ 1321N1 cells. Stills from mNG-BAF_mCherry-NLS cell lines at D1 of collagen invasion. Nuclei were counterstained with SiR-DNA. Scale bar, 50µm. On the right, nuclear contours of invading cells are depicted. Quantification shows the average circularity per track. Error bars represent mean ± SD from 3 independent replicates. n= 393 (parent-SCR), 379 (parent-siLRRC59#1), 633 (LMNA^KO^-SCR) and 276 tracks (LMNA^KO^-siLRRC59#1). Linear mixed model with biological replicates as nested variable, with Tukey correction. Parent-SCR vs parent-siLRRC59#1 (p<0.001), LMNA^KO^-SCR vs LMNA^KO^-siLRRC59#1 (p<0.001), parent-SCR vs LMNA^KO^-SCR (p<0.001), parent-siLRRC59#1 vs LMNA^KO^-siLRRC59#1 (p<0.001), parent-siLRRC59#1 vs LMNA^KO^-SCR (p=0.204), parent-SCR vs LMNA^KO^-siLRRC59#1 (p<0.001); **(H)** Nuclear deformability is decreased in LRRC59-depleted cells. Quantified as the covariance of circularity per track. Error bars represent mean ± SD from 3 independent replicates. n= 393 (parent-SCR), 379 (parent-siLRRC59#1), 633 (LMNA^KO^-SCR) and 276 tracks (LMNA^KO^-siLRRC59#1). Linear mixed model with biological replicates as nested variable, with Tukey correction. Parent-SCR vs parent-siLRRC59#1 (p=0.0011), LMNA^KO^-SCR vs LMNA^KO^-siLRRC59#1 (p<0.0001), parent-SCR vs LMNA^KO^-SCR (p=0.582), parent-siLRRC59#1 vs LMNA^KO^-siLRRC59#1 (p= 0.430). **(I)** LRRC59 depletion decreases overall migration and directionality, especially in combination with LMNA^KO^. Temporal hyperstack of mNG-BAF_mCherry-NLS 1321N1 cells counterstained with SiR-DNA. Scale bar 250µm; **(J)** Directional migration is decreased after LRRC59 depletion, which is even more pronounced in LMNA^KO^ cells. Each line represents mean± 95%CI per condition. Data from 3 independent replicates. n= 254 (parent-SCR), 266 (parent-siLRRC59#1), 369 (LMNA^KO^-SCR) and 264 tracks (LMNA^KO^-siLRRC59#1). Per-track log-log slopes compared by mixed model, BH-adjusted contrasts. Parent-SCR vs parent-siLRRC59#1 (p<0.0001), LMNA^KO^-SCR vs LMNA^KO^-siLRRC59#1 (p=0.0271), parent-SCR vs LMNA^KO^-SCR (p<0.0001), parent-siLRRC59#1 vs LMNA^KO^-siLRRC59#1 (p<0.0001); **(K)** VRK1+2 depletion leads to an increase in nuclear circularity in mNG-BAF_mCherry-NLS 1321N1 cells. Quantification shows the average circularity per track. Error bars represent mean ± SD from 3 independent replicates. n= 241 (SCR) and 320 cells (siVRK1+2). Linear mixed model with biological replicates as nested variable, with Tukey correction (p= 0.0021); **(L)** Schematic overview of the CHIARO nanoindentation set-up. Cells were treated with 100nM LatB 1h prior to measurement. To measure the nuclear stiffness, the probe with cantilever was positioned so that the bead was placed above the cell. It was then lowered and the load-displacement curve was recorded, to calculate the Young’s Modulus; **(M)** Lamin A/C depleted cells have a decreased stiffness compared with controls (1321N1). Graph shows the WT-normalized Young’s modulus. Values were first normalized to the WT mean within each biological replicate to account for inter-experiment variability and subsequently rescaled by multiplication with the global average Young’s Modulus of non-treated 1321N1 cells across experiments. Each point represents a cell, and error bars are mean ± SEM from 3 independent replicates. n= 64 (parent) and 62 cells (LMNA^KO^). Mann-Whitney test on individual cells (p<0.0001); **(N)** Overall BAF depletion increases nuclear stiffness in 1321N1 cells. Quantification as in panel M. Error bars represent mean ± SEM from 3 independent replicates. n= 72 (SCR) and 71 cells (siBAF). Mann-Whitney test on individual cells (p<0.0003); **(O)** BAF^3SA^ and BAF^L58R^ mutant nuclei are stiffer than BAF^WT^ nuclei, while BAF^A12T^ mutant expression has no effect. Endogenous BAF was depleted via siRNA-mediated depletion. Quantification as in panel M. Error bars represent mean ± SEM from 4 independent replicates. n= 97 (WT), 101 (3SA), 89 (L58R) and 100 cells (A12T). Kruskal-Wallis with Dunn’s correction on individual cells. WT vs 3SA (p=0.0022), WT vs L58R (p=0.0063), WT vs A12T (p=0.4447); **(P)** LRRC59 depletion increases nuclear stiffness in 1321N1 cells. Quantification as in panel M. Error bars represent mean ± SEM from only 2 independent replicates. n= 48 (SCR) and 50 cells (siLRRC59#1). Mann-Whitney test on individual cells (p=0.0259).

To test whether changes in BAF mobility directly affect nuclear mechanics, we performed nanoindentation after actin depolymerization with latrunculin B (to minimize cytoskeletal contributions) to obtain a basic and isolated readout of nuclear stiffness (Young’s Modulus) ^41^ (Fig. 6L). In line with previous work ^26,28,42^, lamin A/C depleted cells exhibited decreased nuclear stiffness compared to controls (Fig. 6M). By contrast, total BAF depletion increased nuclear stiffness, further suggesting that loss of BAF’s bridging capacity reduces nuclear deformability (Fig. 6N). Consistent with decreased deformability observed during collagen invasion, both BAF^3SA^ and BAF^L58R^ mutant nuclei were stiffer (Fig. 6O), as were nuclei after LRRC59 depletion (Fig. 6P). Thus, both depletion and stabilization of BAF at the NE trigger nuclear rigidification, suggesting a dynamic turnover is crucial for optimal mechano-resilience. In contrast, BAF^A12T^ nuclei showed no significant change in stiffness (Fig. 6O), which indicates that lamin A/C regulation of nuclear mechanics extends beyond its interaction BAF. These data directly link control of nuclear stiffness through BAF dynamics and its regulation by VRKs and LRRC59-LEMD2 to our observations during 3D invasion (Fig. 5).

Finally, we asked whether defective BAF functions altered the central nuclear mechano-responsive elements it bridges, lamins and chromatin. Lamin A/C levels remained largely unaltered, with only marginal effects of BAF depletion and BAF^L58R^ cells (Suppl. Fig. 6J). In contrast, immunostaining revealed a significant reduction of the H3K9ac-to-H3K9me2,3 and H3K27ac-to-H3K27me2,3 ratios upon persistent (5 days) BAF depletion in 1321N1 cells, indicative of increased chromatin compaction. This global chromatin condensation phenotype was largely rescued by expression of BAF^WT^ or BAF^A12T^ but not by the expression of BAF^3SA^ or BAF^L58R^ (Suppl. Fig. 6G-I), a pattern mirroring the effects of the BAF mutants on 1321N1 invasion. These data suggest that perturbed BAF turnover at the NE alters chromatin compaction and provides a mechanistic explanation for how it confers nuclear mechano-resilience, to enable efficient GBM invasion.

## Discussion

Alterations in the NE proteome have been reported in GBM ^23–26^, but their consequences for nuclear mechanics and invasion have remained unclear. Here, we identified extensive nuclear dysmorphia and NE fragility across GBM patient material and cell lines. Our observations that cells with more extreme nuclear dysmorphia and fragility migrate poorly in collagen matrices suggests that nuclear mechano-resilience is a critical determinant of invasive capacity. To uncover the drivers of this mechanical resilience, we performed differential NE-targeted proteomics, which revealed a compact molecular hub comprising LRRC59, lamin A/C, and VRK2, that regulates BAF mobility at the NE-chromatin interface. While BAF mutations have previously been associated with nuclear stiffening^43^, our data provide a first integrated mechanistic model for a force-coupled BAF-centred acute mechano-adaptive NE node. Our multidimensional data support a model in which invasive GBM cells tune BAF retention at the NE through coordinated scaffolding with lamin A/C and LRRC59 - via regulation of LEMD2^38^, while VRK1/2-mediated phosphorylation modulates timely BAF release from chromatin to enable dynamic chromatin-NE contacts. In this framework, the BAF-centred module functions as a dynamic impact controller. Disconnecting BAF from the NE by reducing LEMD2 interaction (through depletion of LRRC59 or BAF^L58R^) reduces BAF-dependent tensile interactions between the NE and chromatin, thereby increasing nuclear stiffness and reducing nuclear deformability during confined migration, leading to invasive exhaustion (Fig. 4F). In line with this, our observations of elevated heterochromatin levels following chronic BAF depletion (Suppl. Fig. 6G-I), suggests that perturbation of acute BAF adaptive function at the NE may transition to local changes in nuclear organization.

While lamin A/C also controls BAF association with the NE, disruption of this interaction (through lamin A/C depletion or BAF^A12T^) can be compensated by high levels of LRRC59-controlled LEMD2-BAF interactions, as observed in 1321N1 and U-87 MG. Conversely, inhibiting BAF dissociation by depletion of VRK1/2 or via the non-phosphorylatable BAF^3SA^ mutant, locks NE-chromatin crosslinks and reduces their dynamic re-engagement. These static interactions prevent localized mechano-adaptation and similarly lead to decreased nuclear deformability. The fact that both BAF depletion and BAF stabilization increase nuclear stiffness points to a critical dynamic equilibrium. Overt BAF stabilization causes too static NE-chromatin coupling, while excessive BAF mobility at the NE results in loss of effective NE-chromatin crosslinking and reduced elastic capacity. Stress can no longer be effectively dissipated across the NE, as strain distributes poorly, diminishing recoverable deformation. Within a permissive BAF mobility window, intermittent crosslinking enables elastic, load-bearing behaviour, producing a nucleus that is stiff enough to resist NER but soft enough to reversibly deform through spatial constrictions. Supported by our confinement-induced acute impact on BAF mobility (Fig. 5A, B, K), we speculate that context-dependent regulation of BAF mobility sets the effective crosslink density and lifetime, thereby tuning nuclear viscoelasticity to permit recoverable deformation while maintaining structural integrity.^10,21,42^ This model aligns with recent findings by the von Appen group revealing that *in vitro,* BAF forms an elastic surface hydrogel with LEM-domain proteins to reinforce and protect DNA from mechanical stress^44^. Fine-tuned regulation of BAF mobility may therefore be essential for the controlled buildup of this hydrogel, and failure to mount an appropriate mechanostat on BAF could compromise invasive potential. The importance of such dynamic interactions is also illustrated by our previous observations of excessive DNA torsional stress under conditions of altered LEMD2, LRRC59 and importin function at primary nuclei and micronuclei^38,45^. A plausible explanation for why BAF depletion also increases nuclear stiffness is that loss of local NE-chromatin coupling engages a global, nuclear import-driven compensatory response, similar to that observed following acute chromatin decompaction^46^.

Considering the central role of BAF dynamics in nuclear mechano-adaptation, it is tempting to speculate that the actions of LRRC59 and VRK1/2 themselves may be under mechanical control. Both VRK2 and LRRC59 are transmembrane proteins whose nuclear import and function is controlled by importins and requires traversing mechanosensitive nuclear pore complexes^38,47,48^. Supporting context-dependent relocalization, LRRC59 is significantly enriched at the inner nuclear membrane (INM) of invasive 1321N1 cells compared to LN229 and T98G, despite similar total protein levels (Suppl. Fig. 3P). Lamin A/C mechano-adaptive contributions could come from the force-sensitive epitope in its BAF-binding Ig fold, as well as external mechanoresponsive regulation, such as through ATR^39,49–51^. Another implication from our work is that the same factors that tune BAF mobility at the intact NE also govern NE repair dynamics after NER. Perturbation of LRRC59 or VRK1/2 prolong BAF retention at NE lesions and control LEMD2 and ESCRT-III recruitment dynamics^38^, linking steady-state mechanical resilience to acute NE repair capacity. This functional continuity elegantly integrates regulatory concepts at the NE under increasing mechanical strain, from regulation of elastic properties in intact nuclei to the response dynamics to NER, where specific force thresholds govern the recruitment of additional regulatory modules to dynamically handle NE stress.

The prognostic value of *LRRC59*, *VRK1/2*, and *LMNA* expression in GBM patients^26,34,52^, indicates a broader relevance for disease progression. Importantly, our data provides a mechanistic rationale for the previously documented VRK1-VRK2 synthetic lethality in GBM^40^. The fact that *VRK2* is frequently silenced^40,52^ and elevated expression of both LRRC59 and lamin A/C associate with poor prognosis, suggests that distinct patient subgroups may engage different levers of the same mechano-adaptive program, but exposing selective vulnerabilities. The enrichment of BAF foci in SOX2⁺ cells at invasive margins further link NE damage and BAF dynamics to stem-like cancer states implicated in recurrence and therapy resistance. Therapeutic strategies that shift BAF turnover outside the permissive mobility window, for example, through modulation of VRK activity or disrupting LRRC59-LEMD2-BAF engagement, may compromise mechano-adaptation and reduce invasion. Synergy with radiotherapy, DNA damage inducers or nuclear transport inhibitors (e.g., Selinexor ^53^) could rely on this pathway by amplifying DNA damage after NER and compromising NER repair capacity. Looking ahead, extending these findings to additional patient-derived GBM models and orthotopic settings, and quantitatively linking reaction-diffusion parameters of BAF exchange to nuclear viscoelastic models, will refine our mechanistic understanding and inform rational combination therapies.

In sum, this work identified a compact, actionable BAF-centred node - including LRRC59-LEMD2-lamin A/C scaffolding and VRK1/2 phosphorylation - that tunes nuclear mechanics to enable confined GBM invasion. This mechanical logic explains how GBM cells negotiate extreme biophysical constraints and highlights a specific mechano-adaptive vulnerability.

## Methods

### Cell culture

All GBM cell lines used in this study were cultured at 37 °C and 5% CO_2_. We used 1321N1 cells (ECACC 86030402; derived from U-138 MG and frequently named U-118 MG; provided by dr. Stefan Masure, Janssen Pharmaceutica N.V., Beerse, Belgium), LN229 (ATCC CRL-2611, provided by CORE, University of Antwerp), U251-MG (ECACC 09063001; provided by dr. Nicolas Goffart, University of Liège, via CORE, University of Antwerp) and T98G (ECACC 92090213; provided by dr. Nicolas Goffart, University of Liège, via CORE, University of Antwerp). All cell lines were cultured in DMEM with high glucose containing GlutaMax and pyruvate (Thermo Fisher Scientific, 31966021), supplemented with 10% Fetal Bovine Serum. Cells were maintained at a confluency of 70-80% and subcultured using 0.25% Trypsin-EDTA (Thermo Fisher Scientific, 25200072). To count cells, the cell suspension was diluted in a 1:1 ratio with 0.4% Trypan Blue (NanoEntek) and counted using a Countess automated cell counter.

### Stable cell line generation

All stable cell lines were made using lentiviral-generated pools^54^. To control the expression level of the transgenes, different promoters were used. EF1α and CMV promoters were used for high expression, PGK for low expression levels. Fusions of transgenes with mCherry/mNG/eGFP/mEOS/TurboID were generated as Gateway ENTRY plasmids with standard molecular biology procedures^54^. These were recombined with lentiviral destination vectors (pCDH-EF1a-GW-IRES-HYG, pCDH-PGK-GW-IRES-PURO, pLenti-CMV-GW-NEO, pCDH-PGK-GW-IRES-NEO) using Gateway LR clonase reactions, to generate lentiviral transfer vectors. The lentiviral particles were generated using a third-generation lentiviral packaging system, by transfecting Lenti-X 293T cells with the transfer vector and packaging plasmids (Addgene constructs 12251, 12253 and 12259). Three days after transfection, the medium with lentiviral particles was collected and filtered with an 0.45µm filter. To transduce the cell lines, the lentiviral particles were added to the cells. To avoid overexpression of the transgene, multiple, low viral concentrations were added, aiming at single integrations (multiplicity of infection <1). To obtain stable expressing cell populations, antibiotic selection was maintained until non-transduced control cells were dead. Generated cell lines are listed in Suppl. Table 2. Detailed information on cloning procedures and constructs are available upon request.

### siRNA-mediated knockdown

Throughout this study, different siRNAs were used for downregulation of proteins of interest. All of them were purchased from Thermo Fisher Scientific from the Silencer Select product line. siRNA was delivered to the cells with Lipofectamine RNAiMAX (Invitrogen, 13778075) following the manufacturer’s instructions. Cells were processed 36h – 60h after knockdown. Non-targeting control siRNA (Thermo Fisher Scientific, Negative control nr. 1, 4390844) was used as a negative control. Cells were transfected with siRNAs targeting *BANF1* (AGATTGCTATTGTCGTACTA; s16808; 50nM), *LMNA* (s8221; 20nM or 50 nM (U-87 MG)), *LRRC59* (#1: AAGGUGUUACAGCACAUGATT; custom; 20 nM or 50 nM (U-87 MG); #2: GATCAGGAGCGGGAGAGGCAtt; s30851; 20nM), *VRK1* (GCAGUUGGAGAGAUAAUAAtt; s14820; 50nM) or *VRK2* (GACUAGGAAUAGAUUUACAtt; s14825; 50nM). For experiments combining two different siRNAs, non-targeting control siRNA was added to conditions containing only one siRNA to ensure that the total siRNA concentration was consistent across all conditions.

### CRISPR/Cas9 mediated knock-out

For CRISPR-Cas9-mediated KO, crRNA guides for targeting *LMNA* were designed with Benchling. sgRNA was prepared by combining following crRNA guides: (sequence: 5’ TCGCATCACCGAGTCTGAAG3’) and (sequence: 5’CTACTGAGTCAAGGGTCTTG3’) and Alt-R CRISPR tracrRNA (IDT, 1072533) in equimolar concentrations in a sterile microcentrifuge tube to a final duplex concentration of 100 μM, heating at 95°C for 5 min, then cooling it to room temperature on the benchtop. The RNP complex was prepared by mixing sgRNA, Alt-R CRISPR-Cas9 (62 μM) (IDT, 1081060), and OptiMEM (Gibco,31985062), followed by incubation at room temperature for 20min. The RNP complex mixture was then electroporated into 1 × 10⁶ 1321N1 cells using the NEPA21 sonicator (Sonidel) (electroporation settings: poring pulse, 150 V, 4.28 A, 6.18 J; transfer pulse, 20 V, 0.56 A, 1.46 J; impedance 0.035 kΩ) in the presence of an Alt-R CRISPR-Cas9 Electroporation Enhancer (IDT, 1075916). Electroporated cells were immediately transferred to a 75 cm² flask containing pre-warmed complete cell culture medium and allowed to recover for 3 days. Follow by recovery, cells were seeded into 15cm dish (Thermo Fisher Scientific,168381) (500 cells per dish) to enable the expansion of single-cell colonies. Individual colonies were manually picked using cloning discs (Sigma, Z374431), further expanded, and subsequently screened for knockout efficiency by immunoblotting.

### Spheroid invasion assay

To generate spheroids, cells (1000 per well) were plated in a U-bottom 96 well plated coated with anti-adherence solution (Stemcell technologies™, 07010). After 2 days, spheroids were embedded in collagen type I matrix with end concentration of 2 mg/ml. The collagen matrix consisted of DMEM 10x (Sigma-Aldrich, D2429), HEPES (Fisher Bioreagents, BP229), rat tail collagen type I (Corning, 354236), water and NaOH to adjust the pH to 7.4. After polymerization at 37°C, additional medium (100µl) was added to the spheroids. To determine the extent of the invasive growth, an MTT (3-(4,5-dimethylthiazol-2-yl)-2,5-diphenyltetrazolium bromide) staining was done on day 5 or day 7 after collagen embedding. MTT (Sigma, M2128) was added at a concentration of 5mg/ml and incubated for 4-5h to visualize living cells.

### Mechanical confinement (2D)

To confine cells to a defined height, two different mechanical confinement systems were used: the static multi-well confiner, and the dynamic confiner. The static multi-well confiner was used to evaluate the effects of mechanical stress on NER frequency long-term^32,55^. In short, coverslips with regularly spaced PDMS micropillars (confinement slides) with a defined height (4µm) were placed on top of large, PDMS pistons. These PDMS pistons were attached to the lid of a 6-well plate (Mattek, P06G-1.5-20-F), so that cells are confined to the height of the micropillars. Cells were seeded in the 6-well plate at least 24h before confinement. The PDMS confinement slides and pistons were incubated in medium at least 1h before imaging. After placing the lid with pistons and confinement slides on the well plate, the lid was fixed in place with tape, to prevent movement.

The dynamic confiner (4DCell, 1-well dynamic confiner) was used to analyse NER frequency acutely after applying mechanical confinement to the cells (≤15 min.)^32,56^. The working mechanism of the confinement slide is the same, but instead of being attached to the PDMS pillar, the confinement slide is attached to a PDMS suction cup that can be lowered by generating negative pressure. Controlling the pressure inside the suction cup thus allows acute and repetitive confinement. Cells were seeded in 3cm dishes at least one day prior to the experiment, so that confluency of 30-40% is reached at the day of confinement. The confinement slide was incubated in imaging medium for at least 1h prior to the experiment. After removal of excess medium on the cells, the confinement slide is attached to the piston of the suction cup, and placed on the 3cm dish, while generating a pressure of -30 mbar in order to seal the suction cup to the substrate without compressing the cells. Cells were confined by decreasing the pressure to -100 mbar.

### Pillar forest invasion assay

Confined migration of cells was assessed using the pillar forest assay^57^. Two days before cell seeding, the microfluidic chip was casted from PDMS (Neyco, RTV615). After mixing of PDMS-A and crosslinker-B at a 10:1w/w ratio, the mixture was centrifugated at 1000G for 1 min and poured into the moulds. The chip was degassed under vacuum for 30 min and subsequently cured overnight at 60°C. The following day, the chip was removed from the molds and 3mm holes were punched out (Miltex, 15110-30), to form the entryway for the cells. Next, the chip was resized, cleaned with scotch tape and sonicated for 5 min in 70% ethanol. The chip and a glass-bottom 35mm dish (Greiner, 627860) were plasma treated for 45s at maximal power (Harrick PDC-32G-2). The activated surfaces were then put together to stick the PDMS microfluidic chip to the glass-bottom dish. The attached pair was placed at 60°C for 1h to strengthen the bond. Immediately after, the chip was plasma treated again (1min at max) and subsequently coated using Matrigel diluted at 1:10 ratio in DMEM/F-12 (Thermo Fisher Scientific, 31331028) to ensure optimal cell attachment. This mixture was added to the entryways for 30 min, after which the entire chip was covered in microchip medium composed of Fluorobrite DMEM (Thermo Fisher Scientific, 15291866), 10% Fetal Bovine Serum, 1% Penicillin-Streptomycin (Gibco 15140122), 0.5X non-essential amino acid (Thermo Fisher, 11140035) and 25mM HEPES (Thermo Fisher Scientific, 15630049) and left overnight at 37°C. The day of cell seeding, the medium was removed and the cells of interest were subcultured, counted and seeded at 30.000 cells per entryway after staining with SPY650-DNA at 1:1000 (TebuBio, SC501). After the cells attached (+-2h), the chip was covered in microchip medium supplemented with 1:2000 SPY650-DNA. Approximately 5h after seeding of the cells, time-lapse images were acquired using spinning disk confocal microscopy.

### Organotypic brain slices

The protocol for preparing organotypic hippocampal slice cultures were ethically approved by the Norwegian Food Safety Authority (Mattilsynet) and performed in strict accordance with institutional, national, and European guidelines for animal experimentation. Organotypic hippocampal slice cultures were prepared from brains of wild-type (Jackson Laboratory strain: 024275) mice at postnatal day 6–7^58^. Specifically, 350- to 400-µm-thick transverse hippocampal slices were cut using a McIlwain tissue chopper following the dissection of hippocampi from both hemispheres. The dissection was performed inside ice-cold Gey’s Balanced Salt Solution supplemented with 56 mM D-glucose (pH adjusted to 7.3 with NaOH and HCl). Each slice was subsequently transferred onto a hydrophilic transparent polytetrafluoroethylene membrane (pore size: 0.4 µm, diameter: 30 mm, Millipore) inside a 6-well plate. These slices were maintained at the humidified interface between air and culture medium (1 mL per well) in an incubator at 36 °C with 5% CO2 for a minimum of 24 hours before adding the spheroids. The culture medium contained 50% Basal Medium Eagle with Earle’s salts and NaHCO3, 25% Hanks’ Balanced Salt Solution, 25% heat-inactivated horse serum, 1 mM L-glutamine, 100 U/mL penicillin, 0.1 mg/mL streptomycin, 0.25 µg/mL amphotericin B, as well as extra 28 mM D-glucose and 6 mM NaHCO₃. The culture medium was first changed 24 hours after plating, and subsequently every 3–4 days. Chemicals used for the preparation of the cultures were purchased from Sigma-Aldrich.

To generate the spheroids, cells were cultured for 1 day in a 96 well plate coated with anti-adherence solution. On the day of seeding, the spheroids were pipetted up in 1-2 µL of medium and gently positioned against the brain slice. 24h before imaging, SiR-DNA (TebuBio, SC007) was added to the culture medium in the lower compartment in a concentration of 1:500.

### Proteomics

To identify proteins at the NE by mass spectrometry, cells expressing TurboID-LMNB1 or TurboID-H2B were grown in DMEM with 10% dialyzed FBS (free from biotin). For labelling, 500µM biotin (Sigma, B4501) was added to the medium, and cells were incubated for 30 min. at 37°C. They biotinylation reaction was stopped by transferring the dishes to ice and washing twice with ice-cold PBS. The cells were then lysed in RIPA buffer (50 mM Tris HCl pH 7.5, 150 mM NaCl, 1% Triton X-100, 0.1% SDS, 0.5% NaDOC, 5 mM EDTA, 1mM DTT and protease inhibitor) and the lysate was placed on ice for 15 minutes. The samples were sonicated to fragment DNA, centrifuged for 10 minutes at 4°C and the supernatant was collected. Zeba spin columns (Thermo Fisher Scientific, 10280584) were used according to the manufacturer’s protocol to remove unbound biotin from the lysates. After desalting, the lysates were incubated with M-280 Streptavidin dynabeads (Invitrogen, 11206D) for 2h at 4°C on a rotating wheel. Afterwards, the beads were stringently washed twice with RIPA buffer, once with 1 M KCl, once with 0.1 M Na_2_CO_3_, once with 2 mM Urea in 10 mM Tris-HCl pH 8.0, twice with RIPA again, and finally 3 times with PBS, using magnetic pelleting to isolate the beads. The samples were delivered for quantitative tandem mass spectrometry in 250 µl PBS.

### Immunofluorescent staining for cells

For IF stainings, one of the following two protocols was used. Cells were seeded on 12 mm round coverslips (VWR, 631-1577) before fixing with a 4% formaldehyde solution in PEM buffer (80 mM PIPES, 5 mM EDTA, 1 mM MgCl_2_, pH 6.8). After washing with PBS, the cells were permeabilized with 0.2% Triton X-100 in PEM buffer for 2 minutes. To stain the cells, primary and secondary antibodies were diluted in PBS with 0.01% Tween20 (PBS-T) and incubated for 1h to overnight at room temperature. Between antibody incubations, several washes were done with PBS-T and PBS to remove unbound antibodies. Coverslips were afterwards mounted on microscope slides in Mowiol containing Hoechst (1µg/ml) as a nuclear counterstain. Alternatively, cells were seeded in 96-well plates and fixed with 2% PFA in medium for 20 minutes at room temperature. After fixing, cells were permeabilized with Triton X-100 (0.3%) in PBS for 8 minutes and blocked with 50% FBS at room temperature. Primary and secondary antibodies were diluted in 50% and incubated for 1h-2h. Cells were washed several times with PBS in between antibody incubations. Afterwards, cells were incubated with DAPI (1 µg/ml) diluted in PBS for 20 minutes as a nuclear counterstaining. After washing, samples were stored with PBS-NaN_3_ for long-term preservation.

### Immunofluorescent staining for tissues

Tumour tissue of patients diagnosed with glioblastoma was obtained from residual material following standard surgery, performed in Antwerp University Hospital and AZ Nikolaas, and provided by Biobank@UZA (Belgium; ID: BE71030031000) as approved by the local Ethics Committee of the Antwerp University Hospital and University of Antwerp (Belgium; reference number: 13/46/454). Patient anonymization was ensured via a coding system (GR#).

The paraffin-embedded sections, provided by the Center for Oncological Research (CORE, University of Antwerp), were baked for 1h at 60°C, deparaffinized with xylene and rehydrated with graded alcohols. Antigen retrieval was performed using Dako citrate buffer for 40 min at 95°C. After rinsing with PBS, tissue was permeabilized with 1% Triton X-100 in PAV buffer (0.05% Thimerosal, 0.01% NaN_3_, 0.3% Boseral 30T, 10% normal serum in 0.01M PBS (pH 7.4)). Primary antibodies were diluted in PAV buffer and incubated overnight at room temperature. After rinsing with PBS, secondary antibodies, diluted in PAV buffer were incubated for 4h at room temperature. The sections were washed again with PBS, and counterstained with DAPI (5µg/ml). After washing with PBS, coverslips were mounted with Citifluor.

### GBM tissue microarray and immunofluorescent staining

A tissue microarray (TMA) was constructed from formalin-fixed paraffin-embedded (FFPE) glioblastoma (GBM) specimens obtained from 14 patients treated at University Hospitals Leuven (UZ Leuven; IRB approval S62248). The cohort comprised seven newly diagnosed (ND) cases, three patients with paired newly diagnosed and recurrent tumours (ND+REC), and four patients with recurrent disease only (REC). From each specimen, 2-mm cores were extracted from histologically viable regions, including both tumour-enriched areas and regions with low tumour cell density, resulting in a total of 51 cores incorporated into the TMA. Thin 3µm tissue sections were cut and processed for staining according to previously described protocols^59^. DAPI was used to counterstain nuclei.

### Nuclear indentation

Cells were seeded on glass-bottom dishes at least one day prior to measurements. One hour before nanoindentation, the medium was replaced with Fluorobrite medium (Thermo Fisher Scientific, 15291866) supplemented with 10% FBS, 1% Penicillin-Streptomycin (Merck, P4333), 1x GlutaMax (Thermo Fisher Scientific, 31966047) and 25mM HEPES (Sigma, H3537). To minimize cytoskeletal contributions to the measured mechanical response, cells were treated with Latrunculin B (100nM) during this equilibration period to depolymerize the actin cytoskeleton. Nuclear stiffness was measured using a CHIARO nanoindentation system (Optics11, The Netherlands). Measurements were performed using a spherical colloidal probe with a nominal tip radius of 3.5 µm and a spring constant of 0.024 N/m. Prior to each experiment, the cantilever sensitivity was calibrated by indenting a rigid glass surface. For measurements, the probe was positioned above the center of individual cell nuclei using optical guidance. Indentation was performed in displacement-controlled mode, where the CHIARO body was lowered for 10 µm. Force–displacement curves were acquired for individual cells, and the apparent Young’s modulus was calculated by fitting the loading portion of the curve using the Hertz contact model for a spherical indenter:

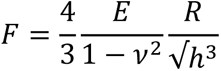

where *F* is the load, *E* is an elastic modulus, υ is the Poisson’s ratio of compressibility, assuming cells and nuclei to be incompressible (Poisson’s ratio ν = 0.5). The quality of each fit was visually inspected to ensure consistency with Hertzian contact mechanics.

### qPCR

Total RNA was isolated using RNeasy mini kit (Qiagen, 74106), according to the manufacturer’s instructions. RNA concentration and purity were determined using an ND-1000 Nanodrop (Thermo Fisher Scientific). cDNA synthesis was performed using 1 µg of total RNA in a total reaction volume of 20 µL with the High-Capacity cDNA Reverse Transcription Kit (Thermo Fisher Scientific, 4368814). cDNA was diluted (1:50) with nuclease-free water, and qRT-PCR was then carried out using iQ SYBR® Green Supermix (Bio-Rad, 1708885) on a CFX-96 thermocycler (Bio-Rad). Expression levels were normalized to the reference gene SF3A1, and the fold change was calculated using the 2-ΔΔCT method, and the results are presented as the mean of three biological replicates. The following primers were used to detect: Total level (Endogenous + exogenous) of BANF1 (Forward: CTGGCTGGGATTGGTGAA, Reverse: CGCCACAAGTGTCTTTCAG), Endogenous level of BANF1 (Forward: CTCTGGGAAGCTCTCAATCC, Reverse: TCGGAGGTGAGTACGACAATAG), SF3A1 (Forward: AGGGTCCAGTGTCCATCAAA, Reverse: AGAGACCTGGTCCGTGAGTG)

### Western blotting

After washing with PBS cells were lysed. The cells Fig. 1F were lysed with RIPA-2% SDS buffer (25 mM Tris HCl pH 7.5, 150 mM NaCl, 2% SDS, 0.5% NaDOC, 1% NP-40) supplemented with 1X of Halt™ Protease & Phosphatase Inhibitor Cocktail (Thermo Scientific; 1861281). The protein concentration was estimated with the Pierce™ BCA Protein Assay Kit (Thermo Scientific™; 23227). The samples were then reduced with 50mM DTT (Sigma-Aldrich®; D9779) in 1X NuPAGE™ LDS Sample Buffer (Invitrogen; NP0007) and boiled for 5 min. at 95°C. For all other western blots, cells were lysed in 2x Laemmli buffer (125mM Tris HCl pH 6.8, 20% glycerol, 4%SDS, 200 mM DTT and bromophenol blue), and lysates were boiled for 10 minutes at 95°C. Afterwards, lysates were separated by SDS-PAGE with a 4-15% or 4-20% gel (Biorad, 4561093 or 4561086) and proteins were transferred to a PVDF membrane (Bio-Rad, 170427) using a semi-dry trans-blotting system (Biorad). The membrane was blocked with a 5% skim milk solution (Millipore, 70166) in PBS-T (0.05% Tween 20) for 1h at room temperature. Next, the membrane was incubated with a primary antibody solution in 5% skim milk overnight at 4°C. After washing of the membrane in PBS-T and PBS, it was incubated for 1h at room temperature with the secondary antibody in 5%skim milk. Proteins were detected by chemiluminescence using the SuperSignal West Pico PLUS Chemiluminescent Substrate, using a Chemidoc developer (Biorad).

### Antibodies

Primary antibodies used were anti-Lamin A/C (Santa Cruz, sc-7292 ; WB, 1 :500), anti-Lamin A/C (Santa Cruz, sc-376248; IF cells; 1:200; IF tissue, 1:400), anti-Lamin B1 (Abcam, ab16048; IF cells, 1:250; IF tissue, 1:500, WB, 1:1000), anti-pSer22 Lamin A/C (Thermo Fisher Scientific, PA5-17113; WB, 1:1000), anti-Lamin B2 (Abcam, ab151735; WB, 1:2000), anti-β-actin (Proteintech, 66009-1-Ig; WB, 1:10000), anti-V5-tag (PTG labs, 14440-1AP; IF, 1:500), anti-γH2AX (Millipore, 05-636; IF, 1:500), anti-BAF (Abcam, ab129184; IF tissue, 1:100), anti-LBR (Abcam ab232731; WB 1:1000), anti-LAP2 ((6E10) Invitrogen MA1-25323; WB 1:1000), anti-LEMD2 (HPA/Sigma HPA017340; WB 1:1000), anti-CHMP7 (Abnova H00091782-B01; WB 1:1000), anti-di/tri-methyl-histone H3(K9) ((6F12) CST 5327S; IF 1:200), anti-acetyl-histone H3 (K9) (CST 9649S; IF 1:400), anti-histone H3 (trimethyl K27) (Abcam ab6002-1001; IF 1:200), anti-histone H3 (acetyl K27) (Abcam ab177178-1006; IF 1:400), Streptavidin-HRP (Thermo Fisher Scientific, s911; WB, 1:5000), and anti-SOX2 (Thermo Fisher Scientific, 53-9811-82). Secondary antibodies included anti-mouse and anti-rabbit -Alexa488, -Alexa568, and -Alexa647 (all Molecular Probes), -Cy3 and -Cy5 (Jackson), -IRDye680, -IRDye800 (LI-COR), and -HRP (Jackson) conjugates.

### Imaging

Images were acquired using different spinning disk confocal microscopes. First, the Nikon CSU-W1 SoRa system was used, with a 20x 0.75 NA objective (Plan APO VC 20x DIC N2), 40x 0.95 NA objective (Plan Apo λ 40x) or 60x 1.20 NA objective (Plan Apo VC 60xA WI DIC N2). For fixed imaging, the Kinetix sCMOS camera was used, for live-cell imaging, the 95B sCMOS camera was used. Secondly, the Dragonfly 505 spinning disk confocal microscope (Andor Technology), with a 20x 0.75 NA air or 60×/1.40NA oil immersion objective. For fixed imaging, a Zyla 4.2 PLUS sCMOS camera was used, for live-cell imaging, an iXon Life 888 EMCCD camera was used. At least 1h prior to live-cell imaging, medium on cells was replaced with imaging medium (Fluorobrite medium supplemented with 10% FBS, 1% Penicillin-Streptomycin, 1x GlutaMax and 25mM HEPES). SPY650-DNA (2000x, TebuBio, SC501) or SiR-DNA (TebuBio, SC007) was added to the imaging medium to visualize the DNA. To visualize the SNAP tag, SiR-647 SNAP-Cell (New England Biolabs, S9102S, 0.5µM) was added to the medium. To acquire label-free images of collagen fibers, second harmonics generation imaging (SHG) was performed on a Zeiss LSM 980 microscope equipped with a C-Apochromat 40×/1.2 W Corr water-immersion objective. mNG-BAF fluorescence was excited at 488 nm using a diode laser and detected with a GaAsP PMT detector. SHG imaging was performed using an INSIGHT X3 DUAL-AX two-photon laser tuned to 810 nm, with signals detected in transmission mode using a BiG.2 Type A GaAsP PMT detector. Images were acquired and analysed using ZEN software (Carl Zeiss).

### Photoconversion

For photoconversion experiments, cells were seeded into Lab-Tek chambered coverslips (Nunc). At least 1h prior to imaging, medium was replaced with Fluorobrite medium supplemented with 10% FBS, 1% Penicillin-Streptomycin, 1x GlutaMax and 25mM HEPES. SPY650-DNA (2000x, TebuBio, SC501) was also added to stain DNA. Photoconversion experiments were performed using a Nikon AX R confocal microscope system. Environmental control during live observation was maintained using a temperature-controlled incubation chamber and CO_2_ levels were maintained at 5%. A CFI Plan Apochromat Lambda D 60×/1.42NA oil immersion objective (WD 0.15) was used for acquisition. For photoconversion, a predefined circular ROI at the NE (2µm²) was stimulated using a 405nm laser at 5% intensity and a 1µs dwell time. Before stimulation, a pre-photoconversion image was acquired. After stimulation, cells were imaged every 500ms for 36 cycles.

### Image Analysis

Most images were processed using the Fiji software^60^. BLEND^61^, a Fiji plugin, was used to accurately detect dysmorphic nuclei in GBM cell lines and quantify morphological features (https://github.com/VerschuurenM/BLEND). BLEND is based on a two-step thresholding to identify seeds, from which the accurate nuclear borders are delineated using dynamic programming. The manual annotation tool included in BLEND was used to label all nuclei in different morphological classes. Nuclei were segmented based on the DNA channel For all other cell morphological quantifications and quantification of lamin intensities, Cellblocks^62,63^ was used (https://github.com/DeVosLab/CellBlocks). It is a modular Fiji macro for high content analysis to measure descriptive features about cell and nucleus as well as intracellular objects. Nuclei were segmented based on the DAPI channel, and mean intensities of other channels in nuclear ROIs was measured. To quantify the fraction of GBM cells undergoing NER and the re-rupture rate, sudden drops of nuclear mCherry-NLS signal were manually counted. To quantify the rupture repair time in GBM cell lines, TrackRuptures, was used (https://github.com/DeVosLab/TrackRuptures)^64^. This FIJI script was used to track nuclear labelled cells over time and detect nuclear ruptures by measuring signal intensity changes of a mCherry-NLS signal. Image preprocessing included intensity normalization over time to account for temporal variations. Nuclei were detected using a Laplacian blob detector based on the DNA channel. Individual nuclei were connected through time using a nearest neighbour algorithm, confined by maximum displacement and tolerant to gaps of limited time span. After manually selecting tracks where ruptures occurred, signal intensities were extracted and analysed using RStudio (4.1.2). The ratio of the mCherry-NLS signal to the DNA signal was calculated, and rupture events were detected when the derivative of this ratio exceeded 1.20. Individual rupture tracks were extracted, normalized, and synchronized to the pre-rupture timepoint. The repair half-time was defined as the first time point where the mCherry-NLS/DNA ratio was equal to or exceeded 50% recovery from the initial mCherry-NLS/DNA drop. The TrackRupture script was also used to extract shape parameters over time, to compare nuclear circularity and deformability during 2D migration, 3D collagen and brain slice invasion (Fig. 2E). To track BAF spots at NER sites over time (after LRRC59 depletion in LMNA^KO^ cells), rupture events were first visually identified using the nuclear mCherry-NLS. ROIs with a fixed diameter were then drawn at rupture sites and manually tracked over time, with a pre-rupture ROI at that site used for signal normalization. Total BAF retention time was defined as the first timepoint where the BAF intensity is reduced to <2.5-fold over the pre-rupture timepoint. In other experiments where BAF retention time was quantified (after VRK1/2 depletion and LRRC59 depletion in parent cells), this was counted manually. TrackMate was used for all other tracking purposes. This Fiji plugin was integrated with cellblocks modalities into a Fiji macro, CellBlocks_Temporal, that creates nuclear, cellular and spot label maps that can be tracked with TrackMate (https://github.com/DeVosLab/CellBlocks_Temporal). For tracking cells during collagen invasion, first a label map of nuclear ROIs was created based on the DNA channel. After removing ROIs detected within the spheroid so that only invading nuclei would be analysed, the label map was then used to track nuclei with TrackMate. After filtering nuclear ROIs based on size, a LAP tracker was used to track nuclei. Thereafter, spot features were extracted and analysed further using RStudio. After further curation of tracks was performed, features like average circularity, deformability, migration distance and MSD were calculated. Nuclear height was measured by first drawing rectangular ROIs around nuclei, and then using an in an in-house Fiji macro script to calculate the Z-intensity profiles of after rolling ball background subtraction. RStudio was then used to determine the edges of the nuclei, which were defined as the inflection points of the intensity curve through the Z-stack. For determining the area increase in the collagen invasion assay at D5/D7 compared to D0, we used a trained pixel-based classifier (Weka segmentation)^65^ or the Ilastik 1.4.1.toolkit^66^ (for Suppl. Fig. 3N and Suppl. Fig. 4G) to generate probability maps. Based on these maps, the spheroid area was calculated at both timepoints. To calculate BAF enrichment at the NE compared to the cytoplasm or nucleoplasm an in house Fiji macro was used, where nuclei were segmented using Li thresholding based on the DNA channel. The nuclear ROI was shrunk, to define the nucleoplasmic ROI. Then, two band-shaped ROIs were defined based on the nucleoplasmic ROI, to delineate the NE and cytoplasm. From these ROIs the BAF mean intensities were extracted. Image quantification of the GBM tissue microarray was performed using the Qupath software (v0.6.0)^67^. Nuclei were detected using the Cell Detection tool, based on thresholding on the DAPI channel. The nuclear ROI was then expanded (with 1.5µm) to account for chromatic aberration. Using manually-defined thresholds, cells were then classified as SOX2- and BAF-positive or -negative. To quantify the spread of photoconverted BAF through the nucleus, a pipeline was developed by the Bioimage Processing Hub (University of Oslo). All custom code for segmentation was written in Python or ImageJ and orchestrated using run_pipeline v0.10 from Bioimage Processing hub (https://github.com/bioimagehub/run_pipeline). Nuclei were segmented using custom Python scripts (scikit-image, SciPy). The steps were Gaussian smoothing, local Sauvola thresholding, size filtering, hole filling and temporal median filtering. The nucleus closest to the photoconversion site was retained, and masks were manually corrected where necessary. The nuclear envelope was located as the intensity ridge along normals to the mask contour. Envelope intensity was then measured as a function of arc length along the nuclear envelope (geodesic distance along the nuclear contour) from the photoconversion site. After subtraction of the pre-conversion frame, a Gaussian was fitted to the envelope intensity profile of the first post-conversion frame, and its width (σ) was used as the spreading distance.6565

### Statistics

All experiments are representative of at least three experimental replicates, unless otherwise indicated in the figure legends (Fig. 4K, Fig. 5P and Suppl. Fig. 1O, 4H). Statistical analyses were performed using Graphpad Prism 10 (GraphPad, CA, USA) or RStudio. P-values were interpreted as follows: NS, P > 0.05 represents no significant difference, ∗ P < 0.05, ∗∗ P < 0.01, ∗∗∗ P < 0.001, and ∗∗∗∗ P < 0.0001. Details regarding statistical significance are included in the respective figure legends. In general, a Shapiro-Wilk test was performed to determine whether data is normally distributed. Afterwards, a Student’s t-test (parametric) or Mann-Whitney test (non-parametric) was used as a measure for statistical significance when comparing two groups, whereas ANOVA (parametric) or Kruskal-Wallis (non-parametric) was used for comparisons involving multiple groups. The Brown-Forsythe ANOVA was used in case of unequal variances. When a statistical difference was found, post-hoc pairwise comparisons between conditions were performed using the recommended multiple comparisons correction. Statistical tests were performed on individual data points, or means of the biological replicates, indicated in the figure legends. To analyse shape and migration parameters during collagen invasion, linear mixed models with the biological replicates as nested factors were used. Re-rupture counts (number of ruptures − 1) were modelled with a negative binomial generalized linear model including cell line, confinement and their interaction, and log-transformed repair half times with a linear model on cell line. Confinement and cell line effects were estimated as ratios of estimated marginal means, with the overall confinement effect averaged over cell lines weighted by sample size and Holm correction for the pairwise comparisons. Directional migration was quantified by the anomalous diffusion exponent \(\alpha\), calculated as the slope of an ordinary least-squares regression of \(\log(\text{MSD})\) on \(\log(\Delta t)\). The exponents were then analysed by linear mixed models with a random intercept for replicate in R (v4.6.0;). P-values (confidence level of 95%) were adjusted by way of Benjamini-Hochberg correction for multiple comparisons.

## Data availability

The authors report that the results of this study are available within the manuscript and supplementary materials. All image analysis scripts are open-source available on GitHub (Materials and Methods). Uncropped western blots are shown in Suppl. Fig. 7.

## Acknowledgements

We thank the MIP Advanced Light Microscopy Core Facility at the Institute for Basic Medical Science (University of Oslo) for providing imaging facilities. Mass spectrometry-based proteomic analyses were performed by the Proteomics Core Facility, Department of Immunology, University of Oslo/Oslo University Hospital, which is supported by the Core Facilities program of the South-Eastern Norway Regional Health Authority. This core facility is also a member of the National Network of Advanced Proteomics Infrastructure (NAPI), which is funded by the Research Council of Norway INFRASTRUKTUR-program (project number: 295910).

## Author contributions statement

Conceptualization, supervision, and funding acquisition: C.C., W.D.V.; Experimental design and execution: S.P., H.K., M.J., R.M., R.T., C.P.O., S.D.B., L.D.C., N.W-E., T.N., T.E., M.P., S.E-M., S.G.; Software development: S.P., M.V., Ø.Ø-F., and W.D.V.; Sample provision: J.D.W., F.D.S.; Data analysis: S.P, M.J., M.V., H.K., I.D., S.D.B., L.E., W.D.V., C.C. Writing: S.P., C.C. and W.D.V. All authors critically revised the manuscript and are accountable for all aspects of the work. All authors read and approved the final manuscript.

## Supplementary Figure Legends

**Supplementary Figure 1. (A)** A high fraction of cells in GBM patient biopsies shows focal BAF accumulation at the nucleus. Each point represents one image. Bars represent mean per patient ± SD; **(B)** GBM nuclei often have a high intensity of BAF. Representative image of a GBM tissue microarray from the invasive margin. Scale bar, 50 µm. **(C)** Quantification shows patient the fraction of BAF-positive nuclei within the SOX2+ and SOX2- population. Points represent different tumour sections. Bars represent mean per patient ± SD; **(D)** GBM cell lines have display different levels of nuclear solidity. RPE1 cells are included as non-malignant control. Error bars represent mean ± SD from 3 (RPE1, U-87 MG), 7 (1321N1) or 4 (U251, LN229, T98G) replicates. n= 1701 cells (RPE1), 1390 (U-87 MG), 2160 (1321N1), 796 cells (U251), 1294 cells (LN229) and 1031 cells (T98G). One-way ANOVA test with Tukey correction on means from each replicate. RPE1 vs U-87 MG (p=0.9848), RPE1 vs 1321N1 (p>0.9999), RPE1 vs U251 (p<0.0001), RPE1 vs LN229 (p<0.0001), RPE1 vs T98G (p<0.0001), U-87 MG vs 1321N1 (p=0.9629), U-87 MG vs U251 (p<0.0001), U-87 MG vs LN229 (p<0.0001), U-87 MG vs T98G (p<0.0001), 1321N1 vs U251 (p<0.0001), 1321N1 vs LN229 (p<0.0001), 1321N1 vs T98G (p<0.0001), U251 vs LN229 (p=0.0014), U251 vs T98G (p<0.0001), LN229 vs T98G (p=0.0002); **(E)** Quantification of western blot data shown in Fig. 1F. Intensities were first normalised to RPE1. Then the ratio between the norm. of intensity of the respective protein and β-actin was calculated. Data from 3 independent replicates. Error bars represent mean ± SD. One-way ANOVA test with Tukey correction. Lamin A/C: overall: p=0.027. RPE1 vs U-87 MG (p=0.152), RPE1 vs 1321N1 (p>0.999), RPE1 vs U251 (p=0.998), RPE1 vs LN229 (p=0.151), RPE1 vs T98G (p=0.997), U-87 MG vs 1321N1 (p=0.246), U-87 MG vs U251 (p=0.280), U-87 MG vs LN229 (p>0.999), U-87 MG vs T98G (p=0.075), 1321N1 vs U251 (p>0.999), 1321N1 vs LN229 (p=0.243), 1321N1 vs T98G (p=0.970), U251 vs LN229 (p=0.278), U251 vs T98G (p=0.951), LN229 vs T98G (p=0.074); pSer22-Lamin A/C: RPE1 vs U-87 MG (p=0.764), RPE1 vs 1321N1 (p>0.999), RPE1 vs U251 (p=0.779), RPE1 vs LN229 (p=0.267), RPE1 vs T98G (p=0.876), U-87 MG vs 1321N1 (p=0.741), U-87 MG vs U251 (p>0.999), U-87 MG vs LN229 (p=0.921), U-87 MG vs T98G (p=0.223), 1321N1 vs U251 (p=0.757), 1321N1 vs LN229 (p=0.251), 1321N1 vs T98G (p=0.893), U251 vs LN229 (p=0.911), U251 vs T98G (p=0.233), LN229 vs T98G (p=0.048); Lamin B1: overall p=0.418; Lamin B2: overall p=0.103; **(F)** Quantification of lamin A/C intensity after normalization to RPE1. Error bars represent mean ± SD from 3 replicates. n=955 cells for all conditions. Linear mixed model with wells and replicates as nested variable, with Tukey correction. RPE1 vs U-87 MG (p=0.9532), RPE1 vs 1321N1 (p<0.0001), RPE1 vs U251 (p<0.0001), RPE1 vs LN229 (p=0.9981), RPE1 vs T98G (p<0.0001), U-87 MG vs 1321N1 (p<0.0001), U-87 MG vs U251 (p<0.0001), U-87 MG vs LN229 (p=0.7822), U-87 MG vs T98G (p<0.0001), 1321N1 vs U251 (p=0.9736), 1321N1 vs LN229 (p<0.0001), 1321N1 vs T98G (p=0.9976), U251 vs LN229 (p=0.0006), U251 vs T98G (p=0.8296), LN229 vs T98G (p<0.0001); **(G)** Quantification of lamin B1 intensity after normalization to RPE1. Error bars represent mean ± SD from 3 replicates. n=955 cells for all conditions. Linear mixed model with wells and replicates as nested variable, with Tukey correction. RPE1 vs U-87 MG (p<0.001), RPE1 vs 1321N1 (p<0.001), RPE1 vs U251 (p=0.98034), RPE1 vs LN229 (p=0.6554), RPE1 vs T98G (p=0.2440), U-87 MG vs 1321N1 (p<0.001), U-87 MG vs U251 (p<0.001), U-87 MG vs LN229 (p=0.00598), U-87 MG vs T98G (p=0.0597), 1321N1 vs U251 (p<0.001), 1321N1 vs LN229 (p<0.001), 1321N1 vs T98G (p<0.001), U251 vs LN229 (p=0.2489), U251 vs T98G (p=0.0433), LN229 vs T98G (p=0.9791); **(H, I)** GBM cell lines have variable levels of NE proteins. Quantification shows the ratio of the intensity of the respective protein to β-actin. One-way ANOVA with Tukey’s multiple comparison’s test. LAP2: 1321N1 vs U251 (p=0.986), 1321N1 vs LN229 (p=0.877), 1321N1 vs T98G (p=0.095), U251 vs LN229 (p=0.975), U251 vs T98G (p=0.059), LN229 vs T98G (p=0.033); LBR: 1321N1 vs U251 (p=0003), 1321N1 vs LN229 (p=0.866), 1321N1 vs T98G (p=0.883), U251 vs LN229 (p=0.007), U251 vs T98G (p=0.001), LN229 vs T98G (p=0.482); LEMD2: 1321N1 vs U251 (p=0.036), 1321N1 vs LN229 (p=0.805), 1321N1 vs T98G (p=0.998), U251 vs LN229 (p=0.128), U251 vs T98G (p=0.056), LN229 vs T98G (p=0.935); CHMP7: overall p=0.796; **(J)** Immunofluorescent staining of lamin A/C in U251 cells shows lamin defects in dysmorphic cells. Scale bar, 5μm; **(K)** GBM cells are plastic and can undergo dramatic shape changes over time, especially over time. Stills from mCherry-NLS LN229 cells, counterstained with SPY-DNA. Scale bar, 10µm. Quantification shows nuclear deformability as covariance of circularity over time. Error bars show median with interquartile range. Data from 3 biological replicates. n=723 (LN229), 747 (LN229), 710 (LN229) and 888 cells (T98G). Linear mixed model with biological replicates as nested variable, with Tukey correction. **(L)** Graph shows the fraction of nuclei in each cell line that ruptures spontaneously or during confinement to 4µm during 6h. Error bars represent mean ± SD from 3 replicates. Ordinary one-way ANOVA test with Bonferroni correction. 1321N1-unconfined vs 1321N1-confined (p>0.9999), U251-unconfined vs U251-confined (p=0.7289), LN229-unconfined vs LN229-confined (p=0.0377), T98G-unconfined vs T98G-confined (p=0.7452). **(M)** Dysmorphic nuclei, especially kidney-shaped and polylobed, are more prone to NER. Graph shows the fraction of cells within each morphological subtype (across GBM cell lines) that rupture. Error bars represent means ± SEM from 4 replicates. Kruskal-Wallis with Dunn’s correction. Normal vs nuclear bleb (p=0.1258), normal vs kidney (p=0.0199), normal vs constricted (p>0.9999), normal vs poylobed (p=0.0013). **(N)** Leakage of mCherry-NLS upon rupture in polylobed nuclei often stays restricted to only one lobe, suggestive of a intranuclear diffusion barrier. Stills from LCI of mCherry-NLS T98G cells. **(O)** There is no difference in repair kinetics between GBM cell lines. Quantification of nuclear mCherry-NLS over time in mCherry-NLS GBM cells. Data from 3 independent replicates. n= 4 ruptures (1321N1), 42 ruptures (U251), 176 ruptures (LN229) and 63 ruptures (T98G). **(P)** Repetitive NERs often happen at different locations at the NE, shown by the recruitment of SNAP-BAF to different rupture sites at the NE (indicated by arrowhead). Scale bar, 10µm. **(Q)** NERs do not preclude subsequent cell division. Stills from LCI of mCherry-NLS LN229 cells. **(R)** All GBM cell lines are able to maintain stable proliferation rates of extended periods of time. **(S)** Nuclei can be uniformly confined with the chronic cell confiner. Unconfined (left) and confined (right) nuclei, stained with SiR-Hoechst. Scale bar in all directions, 5µm. Quantification shows nuclear height of GBM cells with or without confinement. Error bars show mean ± SD from 3 replicates. One-way ANOVA test with Tukey correction on means from each replicate. 1321N1-unconfined vs U251-unconfined (p=0.0083), 1321N1-unconfined vs LN229-unconfined (p=0.1769), 1321N1-unconfined vs T98G-unconfined (p=0.0011), U251-unconfined vs LN229-unconfined (p<0.0001), U251-unconfined vs T98G-unconfined (p=0.9856), LN229-unconfined vs T98G-unconfined (p<0.0001), 1321N1-unconfined vs 1321N1-confined (p<0.0001), U251-unconfined vs U251-confined (p<0.0001), LN229-unconfined vs LN229-confined (p=0.0011), T98G-unconfined vs T98G-confined (p<0.0001). **(T)** Nuclei often repeatedly rupture during mechanical confinement. Stills from LCI of mCherry-NLS T98G cells, counterstained with SiR-DNA, with arrowheads indicating rupture events. **(U)** 1321N1 nuclei experience ruptures upon acute confinement when confined to 3µm, but not upon confinement to 4 µm. Data from 2 (4µm) or 3 replicates (3µm). Error bars represent mean± SD. Unpaired t-test (p=0.1731).

**Supplementary Figure 2. (A)** RPE1 cells migrate further than 1321N1 and U-87 MG cells. Quantification shows the net displacement of cells after 6h. Error bars represent means ± SD from 3 replicates. n=341 (RPE1), n=891 (U-87 MG), n=1117 cells (1321N1). One-way ANOVA with Holm-Sidák’s multiple comparison’s test on means from each replicate. RPE1 vs U-87 MG (p=0.0074), RPE1 vs 1321N1 (p=0.0060), U-87 MG vs 1321N1 (p=0.5639); **(B)** Directional migration in 1321N1, RPE1, and U-87 MG, as shown by the slope of the mean squared displacement (MSD). Each line represents mean ± 95% CI per cell line. Data from 3 independent replicates. n=341 (RPE1), 891 (U-87 MG) and 1117 cells (1321N1). Per-track log-log slopes compared by mixed model, Tukey-adjusted. RPE1 vs U-87 MG (p<0.0001), RPE1 vs 1321N1 (p=0.0001), U-87 MG vs 1321N1 (p=0.0105); **(C)** Overview of mNG-BAF_mCherry-NLS 1321N1 cells migrating from a spheroid into collagen at D1. Scale bar, 100µm. **(D)** The average nuclear circularity of 1321N1 cells decreases when they are invading in a 3D collagen matrix or organotypic brain slice, when compared to a 2D culture. Lines represent median. n= 11 (2D), 12 (collagen) and 11 cells (brain slice). One-way ANOVA test with Tukey correction. 2D vs collagen (p<0.0001), 2D vs brain slice (p=0.0407), collagen vs brain slice (0.0741); **(E)** 1321N1 nuclei deform more when migrating into a 3D collagen matrix or organotypic brain slice, when compared to a 2D culture. Lines represent median. n= 11 (2D), 12 (collagen) and 11 cells (brain slice). Kruskal-Wallis with Dunn’s correction. 2D vs Collagen (p<0.0001), 2D vs brain slice (p=0.0141), collagen vs brain slice (0.6317). **(F)** Minimum feret’s distance of 1321N1 nuclei migrating in 2D or invading into a 3D collagen matrix or organotypic brain slice. Lines represent median. n= 10 (2D), 10 (collagen) and 12 cells (brain slice). One-way ANOVA test with Tukey correction. 2D vs collagen (p<0.0001), 2D vs brain slice (p<0.0001), collagen vs brain slice (0.9911).

**Supplementary Figure 3. (A)** Venn diagram showing the number of identified NE proteins per GBM cell line. **(B)** *LMNA* expression levels scale with tumour grade in glioma tumours. Data from Rembrandt data set. Each point represents a sample. Boxplot: centre line represents median, box limits represent 25th to 75th percentiles, whiskers represent 10 to 90 percentiles. n=2 (Grade I), 98 (Grade II), 85 (Grade III), 130 samples (Grade IV). Kruskal-Wallis with Dunn’s correction. Grade I vs Grade II (p>0.9999), Grade I vs Grade III (p=0.7630), Grade I vs Grade IV (p=0.0463). **(C)** GBM tumour samples have a higher level of *LMNA* mRNA than non-tumour samples. Data from Rembrandt data set. Each point represents a sample. Boxplot: centre line represents median, box limits represent 25th to 75th percentiles, whiskers represent 10 to 90 percentiles. n= 28 (non-tumour), 65 (unknown), 11 (mixed glioma), 67 (oligodendroglioma), 147 (astrocytoma) and 219 (GBM). Kruskal-Wallis with Dunn’s correction. Non-tumour vs unknown (p<0.0001), non-tumour vs mixed glioma (p=0.0561), non-tumour vs oligodendroglioma (p=0.1219), non-tumour vs astrocytoma (p=0.0745), non-tumour vs GBM (p<0.0001). **(D)** Kaplan-Meier survival curves show that elevated *LMNA* expression is associated with reduced patient survival. Log-rank test (p<0.0001); **(E)** Western blot confirming the absence of lamin A/C in LMNA^KO^ cells. β-actin was used as a loading control; **(F)** LMNA^KO^ cells are more susceptible to NER than 1321N1 parent cells. Quantification shows the fraction of nuclei that ruptures during imaging. Bars represent mean ± SD from 3 replicates-**(G)** LMNA^KO^ cells have a lower proliferation rate than parent 1321N1 cells. Data from 3 replicates. **(H)** LMNA^KO^ cells have a higher level of γH2AX than parent 1321N1 cells. IF stainings of 1321N1 parent and LMNA^KO^ cells. Quantification shows the spot occupancy of γH2AX per nucleus. Error bars represent mean ± SEM from 4 independent replicates. n= 446 (Parent) and 473 cells (LMNA^KO^). Mann-Whitney test on replicates (p=0.0286). **(I)** LMNA^KO^ 1321N1 cells can invade as far into a 3D collagen matrix as 1321N1 parent cells. Quantification shows the area increase after 7 days, with each point representing a spheroid. Error bars represent mean ± SD of all spheroids. Data from 3 control and 3 LMNA^KO^ clones. n=16 (parent) and 14 (LMNA^KO^). Unpaired t-test (p=0.6125); **(J)** Kaplan-Meier survival curves show that elevated *LRRC59* expression is associated with reduced patient survival. Log-rank test (p<0.0001). **(K)** GBM tumour samples have a higher level of *LRRC59* mRNA than non-tumour samples. Data from Rembrandt data set. Each point represents a sample. Boxplot: centre line represents median, box limits represent 25th to 75th percentiles, whiskers represent 10 to 90 percentiles. n= 28 (non-tumour), 65 (unknown), 11 (mixed glioma), 67 (oligodendroglioma), 147 (astrocytoma) and 219 (GBM). Ordinary one-way ANOVA with Dunnett’s multiple correction’s test. Non-tumour vs unknown (p<0.0001), non-tumour vs mixed glioma (p=0.1034), non-tumour vs oligodendroglioma (p<0.0001), non-tumour vs astrocytoma (p<0.0001), non-tumour vs GBM (p<0.0001). **(L)** *LRRC59* expression levels increases with tumour grade in glioma tumours. Data from Rembrandt data set. Each point represents a sample. Boxplot: centre line represents median, box limits represent 25th to 75th percentiles, whiskers represent 10 to 90 percentiles. n=2 (Grade I), 98 (Grade II), 85 (Grade III), 130 samples (Grade IV). Kruskal-Wallis with Dunn’s correction. Grade I vs Grade II (p>0.9999), Grade I vs Grade III (p=>0.9999), Grade I vs Grade IV (p=0.7501). **(M)** U251 cells have a reduced invasiveness upon combined depletion of LRRC59 and lamin A/C. Lamin A/C depletion on its own reduces invasion in U251 cells, while LRRC59 depletion shows no significant effect. Representative images of spheroids after 5 days of invasion into a collagen matrix, stained with MTT. Quantification shows the ratio of the total spheroid area at D5 compared to D0 for U251 spheroids. Bars represent mean ± SEM. Data from 3 independent replicates. **(N)** Invasion decreases upon depletion of LRRC59 on its own or combined with lamin A/C depletion in U-87 MG cells. Quantification shows the ratio of the total spheroid area at D3 compared to D0 for U-87 MG spheroids. Bars represent mean ± SEM. Data from 3 independent replicates. n= 21 (SCR), 23 (siLRRC59), 19 (siLMNA) and 22 spheroids (siLRRC59+siLMNA). Brown-Forsythe ANOVA test with Dunnett’s correction on spheroids. SCR vs siLRRC59 (p<0.0001), siLMNA vs siLRRC59+siLMNA (p=0.0025), SCR vs siLMNA (p=0.093), siLRRC59 vs siLRRC59+siLMNA (p=0.844), siLRRC59 vs siLMNA (p=0.006), SCR vs siLRRC59+siLMNA (p<0.0001); **(O)** BAF is retained longer at NE lesions in mNG-BAF_mCherry-NLS (parent) 1321N1 cells after siRNA-mediated LRRC59 depletion. Manual quantification of BAF retention time per rupture. Line represents median. n=45 (PAR-SCR) and 16 ruptures (PAR-siLRRC59). Mann-Whitney test on spheroids (p=0007); **(P)** Total LRRC59 protein levels are similar in 1321N1, LN229 and T98G cells. β-actin was used as a loading control.

**Supplementary Figure 4. (A)** RT-qPCR shows endogenous BAF expression is reduced after siRNA-mediated knockdown in both untransduced 1321N1 cells and 1321N1 cells transduced with mEOS-BAF^WT^. Bars show mean ± SEM from 3 independent replicates. Ordinary one-way ANOVA test with Šídák’s correction. Parent-SCR vs parent-siBAF (p=0.0006), parent-SCR vs WT-BAF_SCR (p=0.35), parent-siBAF vs WT-BAF_siBAF (p>0.9999), WT-BAF_SCR vs WT-BAF_siBAF (p=0.0057); **(B)** RT-qPCR shows total BAF expression (endogenous + exogenous) is reduced after siRNA-mediated knockdown in both untransduced 1321N1 cells and 1321N1 cells transduced with mEOS-BAF^WT^. Bars show mean ± SEM from 3 independent replicates. Ordinary one-way ANOVA test with Šídák’s correction. Parent-SCR vs parent-siBAF (p=0.0008), parent-SCR vs WT-BAF_SCR (p=0.9054), parent-siBAF vs WT-BAF_siBAF (p=0.8779), WT-BAF_SCR vs WT-BAF_siBAF (p=0.0055); **(C)** Western blot showing protein levels of mEOS-BAF^WT^, mEOS-BAF^3SA^, mEOS-BAF^L58R^ or mEOS-BAF^A12T^ after transduction in 1321N1 cells. β-actin is used as a loading control; **(D)** BAF depletion reduces invasiveness in U251 and U-87 MG cells. Representative images of spheroids after 5 days of invasion into a collagen matrix, stained with MTT. Scale bar, 1mm; **(E)** Quantification shows the ratio of the total spheroid area at D5 compared to D0 for U251 spheroids. Bars represent mean ± SEM. Data from 4 independent replicates. n= 28 spheroids (SCR), 31 (siBAF). Mann Whitney test on spheroids (p<0.0001); **(F)** Quantification shows the ratio of the total spheroid area at D5 compared to D0 for U-87 MG spheroids. Bars represent mean ± SEM. Data from 4 independent replicates. n= 32 spheroids (SCR), 33 (siBAF). Mann Whitney test on spheroids (p<0.0001); **(G)** BAF depletion reduces invasiveness in U-87 MG cells after 3 days of invasion. Representative images of spheroids in a collagen matrix, stained with MTT. Scale bar, 1mm; **(H)** Quantification shows the ratio of the total spheroid area at D3 compared to D0 for U-87 MG spheroids. Bars represent mean ± SEM. Data from 3 independent replicates. n= 14 spheroids (SCR), 14 (siBAF). Unpaired t-test on spheroids (p=0.0005).

**Supplementary Figure 5. (A)** VRK1+2 depletion leads to increased BAF enrichment at the NE. Stills from LCI of mEOS-BAF^WT^ 1321N1 nuclei counterstained with SPY650-DNA. Scale bar, 5µm; **(B)** LRRC59 depletion leads to decreased BAF enrichment at the NE, especially in LMNA^KO^ cells. Stills from LCI of mEOS-BAF^WT^ 1321N1 nuclei counterstained with SPY650-DNA. Scale bar, 5µm; **(C)** Lamin A/C depletion leads to further decrease of BAF enrichment at the NE in L58R cells, LRRC59 depletion does not. Stills from LCI of mEOS4b-BAF^WT^ 1321N1 nuclei counterstained with SPY650-DNA, after siRNA-mediated depletion of endogenous BAF. **(D)** Quantification shows the ratio of the mean BAF intensity at the NE over the mean BAF intensity in the nucleoplasm. Error bars represent mean ± SEM from 3 independent replicates, with each point representing one cell. n= 34 (SCR), 35 (siLMNA), 34 (siLRRC59#1) and 35 cells (siLRRC59#2). Ordinary one-way ANOVA test with Dunnet’s correction. SCR vs. siLMNA (p<0.0001), SCR vs. siLRRC59#1 (p=0.0093), SCR vs. siLRRC59#2 (p=0.1027); **(E)** Stills from photoconversion experiments of mEOS-BAF 1321N1 cells, where BAF in a small ROI at the NE was photoconverted and followed over time. BAF^3SA^ has a decreased mobility, while mobility of BAF^L58R^ is increased. Scale bars, 5µm. **(F)** Lamin A/C depletion, but not LRRC59 depletion leads to further hypermobilization of BAF^L58R^. Quantification like main figure 5H. Error bars represent mean ± SEM from 3 independent replicates. Ordinary one-way ANOVA test with Dunnett’s correction SCR vs LMNA (p=0.0010), SCR vs siLRRC59#1 (p=0.6614), SCR vs siLRRC59#2 (p=0.2352). **(G)** VRK depletion restricts BAF mobility in mEOS-BAF^WT^ cells in the nucleoplasm. Quantification as for main figure 5H. Error bars represent mean ± SEM from 2 independent replicates. n=24 (SCR) and 27 cells (siVRK1+2). Unpaired t-test on individual cells (p= 0.0002).

**Supplementary Figure 6. (A)** Effects of BAF^L58R^ on nuclear shape and deformability become more prominent at D5 of collagen invasion. Stills from live cell imaging of mEOS4b-BAF rescue cell lines (1321N1) at D0 and D5 of collagen invasion. Endogenous BAF was depleted via siRNA-mediated knockdown and nuclei were counterstained with SiR-DNA. Scale bar, 50µm. **(B)** Depletion of LRRC59 changes nuclear shape, especially in LMNA^KO^ 1321N1 cells. While nuclei normally adopt an arrowheaded or ellipsoid shape during invasion into collagen, they become more circular and less deformable during invasion. Quantification shows the minimal circularity per track, average aspect ratio per track and maximal elongation (maximal aspect ratio) per track. Error bars represent mean ± SD from 3 independent replicates n= 393 (parent-SCR), 379 (parent-siLRRC59#1), 633 (LMNA^KO^-SCR) and 276 tracks (LMNA^KO^-siLRRC59#1). Linear mixed model with biological replicates as nested variable, with Tukey correction. Min. circularity: Parent-SCR vs parent-siLRRC59#1 (p<0.001), LMNA^KO^-SCR vs LMNA^KO^-siLRRC59#1 (p<0.0001), parent-SCR vs LMNA^KO^-SCR (p<0.001), parent-siLRRC59#1 vs LMNA^KO^-siLRRC59#1 (p= 0.0010); Average aspect ratio: Parent-SCR vs parent-siLRRC59#1 (p<0.001), LMNA^KO^-SCR vs LMNA^KO^-siLRRC59#1 (p<0.0001), parent-SCR vs LMNA^KO^-SCR (p<0.001), parent-siLRRC59#1 vs LMNA^KO^-siLRRC59#1 (p p<0.001); Max. aspect ratio: Parent-SCR vs parent-siLRRC59#1 (p<0.001), LMNA^KO^-SCR vs LMNA^KO^-siLRRC59#1 (p<0.0001), parent-SCR vs LMNA^KO^-SCR (p<0.001), parent-siLRRC59#1 vs LMNA^KO^-siLRRC59#1 (p=0.0599); **(C)** LRRC59 depletion decreases net displacement (over 2h) of 1321N1 cells invading in collagen. Error bars represent mean ± SD from 3 independent replicates. Linear mixed model with biological replicates as nested variable, with Tukey correction. Parent-SCR vs parent-siLRRC59#1 (p<0.001), LMNA^KO^-SCR vs LMNA^KO^-siLRRC59#1 (p<0.0001), parent-SCR vs LMNA^KO^-SCR (p=0.0899), parent-siLRRC59#1 vs LMNA^KO^-siLRRC59#1 (p=0.0741); **(D)** Nuclei are more round and less deformable after VRK1+2 depletion. Stills from mNG-BAF_mCherry-NLS 1321N1 cell during invasion into collagen (D0). Scale bar, 50µm. **(E)** Nuclei of VRK1+2-depleted cells do not elongate as much as untreated nuclei during invasion into a 3D collagen matrix, shown by the reduced maximal aspect ratio per track. Error bars represent mean ± SEM from 3 independent replicates. Linear mixed model with biological replicates as nested variable, with Tukey correction; **(F)** Stills from LCI of a VRK1+2-depleted mNG-BAF_mCherry-NLS 1321N1 cell during invasion into collagen (D0). This nucleus is unable to efficiently pass a constriction and ruptures twice (arrowheads). Scale bar, 20 µm. **(E)** Chromatin is more compacted in BAF-depleted cells and in BAF^3SA^ and BAF^L58R^ rescues. IF stainings of 1321N1 cells 5 days after endogenous BAF-knockdown. Scale bar, 25µm. **(F)** Quantification showing the ratio of H3K9-acetylation over H3K9-methylation. Each dot represents a cell. Error bars represent mean ± SEM from 3 independent replicates. n= 1075 cells for each condition. REML-fitted linear mixed-effects model with replicate and well as random effects, Kenward–Roger degrees of freedom, and Benjamini–Hochberg-adjusted p-values. Parent-SCR vs Parent-siBAF (p<0.0001), Parent-SCR vs. BAF^WT^ (p<0.0001), BAF^WT^ vs BAF^3SA^ (p <0.0001), BAF^WT^ vs BAF^L58R^ (p <0.0001), BAF^WT^ vs BAF^A12T^ (p<0.0001). **(G)** Quantification of IF stainings of 1321N1 cells 5 days after endogenous BAF knockdown, showing the ratio of H3K27-acetylation over H3K27-methylation. Each dot represents a cell. Error bars represent mean ± SEM from 3 independent replicates. n= 1036 cells for each condition. REML-fitted linear mixed-effects model with replicate and well as random effects, Kenward–Roger degrees of freedom, and Benjamini–Hochberg-adjusted p-values. Parent-SCR vs Parent-siBAF (p<0.0001), Parent-SCR vs. BAF^WT^ (p<0.0001), BAF^WT^ vs BAF^3SA^ (p <0.0001), BAF^WT^ vs BAF^L58R^ (p <0.0001), BAF^WT^ vs BAF^A12T^ (p<0.0001). **(H)** Quantification of IF stainings of 1321N1 cells 5 days after endogenous BAF knockdown, showing the lamin A/C levels in 1321N1 cells 5 days after endogenous BAF-knockdown. Each dot represents a cell. Error bars represent mean ± SEM from 3 independent replicates. n= 999 cells for each condition. REML-fitted linear mixed-effects model with replicate and well as random effects, Kenward–Roger degrees of freedom, and Benjamini–Hochberg-adjusted p-values. Parent-SCR vs Parent-siBAF (p=0.0331), Parent-SCR vs. BAF^WT^ (0.0693), BAF^WT^ vs BAF^3SA^ (p=0.0691), BAF^WT^ vs BAF^L58R^ (p=0.0121), BAF^WT^ vs BAF^A12T^ (p=0.1653).

## Supplementary Video Legends

**Supplementary video 1:** LN229 nucleus counterstained with SPY650-DNA in a 2D culture undergoing shape deformations. DNA channel is shown. Scale bar, 10 µm.

**Supplementary video 2:** GBM nuclei spontaneously rupture and repair. Video of a T98G mCherry-NLS nucleus stained with SPY650-DNA. First window shows mCherry-NLS (red in overlay), second window shows SPY650-DNA (grey in overlay), last window shows overlay. Scale bar, 10 µm.

**Supplementary video 3**: Proliferating dysmorphic GBM nuclei spontaneously rupture and repair. Video of a LN229 mCherry-NLS nucleus stained with SPY650-DNA rupturing after mitosis. Overlay with mCherry-NLS (red in overlay) and SPY650-DNA (grey in overlay). Scale bar, 10 µm.

**Supplementary video 4**: Leakage of mCherry-NLS upon rupture in polylobed nuclei often stays restricted to only one lobe, suggestive of a intranuclear diffusion barrier. Video shows T98G mCherry-NLS nucleus stained with SPY650-DNA. First window shows mCherry-NLS (red in overlay), second window shows overlay with SPY650-DNA in grey. Scale bar, 20 µm.

**Supplementary video 5:** Repetitive NERs often happen at different locations at the NE, shown by the recruitment of SNAP-BAF to different rupture sites at the NE. Video shows a LN229 mCherry-NLS SNAP-BANF1 cell undergoing multiple ruptures. First window shows SNAP-BAF (cyan in overlay), second window shows mCherry-NLS (red in overlay), third window shows SPY650-DNA (grey in overlay), last window shows overlay. Scale bar, 10µm.

**Supplementary video 6:** Video from mNG-BAF_mCherry-NLS 1321N1 cells migrating from a spheroid into collagen at D1. First window shows mNG-BAF (cyan in overlay), second window shows mCherry-NLS (red in overlay), third window shows SiR-DNA (grey in overlay), last window shows overlay. Scale bar, 250µm.

**Supplementary video 7:** Crop from video 6, showing mNG-BAF_mCherry-NLS 1321N1 cells undergo deformations and ruptures during migration into collagen. First window shows mNG-BAF (cyan in overlay), second window shows mCherry-NLS (red in overlay), third window shows SiR-DNA (grey in overlay), last window shows overlay. Scale bar, 100µm

**Supplementary video 8:** Video from mNG-BAF_mCherry-NLS 1321N1 cells migrating from a spheroid into an organotypic brain slice at D5. Overlay shows mNG-BAF (cyan), mCherry-NLS (red) and SiR-DNA (grey). Scale bar, 500µm.

**Supplementary video 9-10**: Crops from video 8, showing mNG-BAF_mCherry-NLS 1321N1 cells undergo deformations and ruptures during migration into an organotypic brain slice. First window shows mNG-BAF (cyan in overlay), second window shows mCherry-NLS (red in overlay), last window shows overlay (mNG-BAF in cyan, mCherry-NLS in red and SiR-DNA in grey). Scale bar, 50µm.

**Supplementary video 11**: Videos of ruptures in mNG-BAF_mCherry-NLS LMNA^KO^ 1321N1 cells treated with SCR or LRRC59 siRNA, showing increased BAF accumulation and retention after LRRC59 depletion. Scale bars, 10µm.

**Supplementary video 12**: BAF^3SA^ and BAF^L58R^ cells invade less efficiently in a pillar forest with 2 µm constrictions. Video shows mEOS4b-BAF rescue cell lines (1321N1) at D0 of collagen invasion. Endogenous BAF was depleted via siRNA-mediated knockdown and nuclei were counterstained with SPY650-DNA.

**Supplementary video 13**: During confined migration of a 1321N1 cell through a pillar forest, mNG-BAF enriches locally at sites of constriction. This was not associated with ruptures. 1321N1 mNG-BAF_mCherry-NLS cells were counterstained with SPY650-DNA.

**Supplementary video 14**: BAF mutants have a different mobility in 1321N1 cells after photoconversion. First window shows photoconverted BAF. The overlay shows photoconverted BAF (BAF-561nm) in red and non-photoconverted BAF (BAF-488nm) in greys. Scale bar, 5µm.

**Supplementary video 15**: BAF mobility is reduced during confinement. Timelapse of 1321N1 mEOS-BAF^WT^ cells with and without confinement, during photoconversion. Scale bar, 10 µm

**Supplementary video 16**: Changing BAF mobility affects nuclear shape during invasion (in BAF^3SA^ and BAF^L58R^ cells). Videos show mEOS4b-BAF rescue cell lines (1321N1) at D0 of collagen invasion. Endogenous BAF was depleted via siRNA-mediated knockdown and nuclei were counterstained with SiR-DNA. Scale bar, 100µm

**Supplementary video 17**: Videos show collagen invasion of mNG-BAF_mCherry-NLS wildtype or LMNA^KO^ 1321N1 cells, treated with SCR or LRRC59 siRNA (D0). Nuclei were counterstained with SiR-DNA. Scale bar, 200µm

**Supplementary video 18**: Detail from mNG-BAF_mCherry-NLS 1321N1 cells after co-depletion of VRK1 and 2 during migration into a collagen matrix, showing several ruptures when nuclei attempt to pass through a constriction. First window shows mNG-BAF (cyan in overlay), second window shows mCherry-NLS (red in overlay), third window shows SiR-DNA (grey in overlay), last window shows overlay. Scale bar, 50µm

