## Supplementary figures for "BAF mobility tunes nuclear mechanics to enable confined invasion in glioblastoma"

### Supplementary figure 1

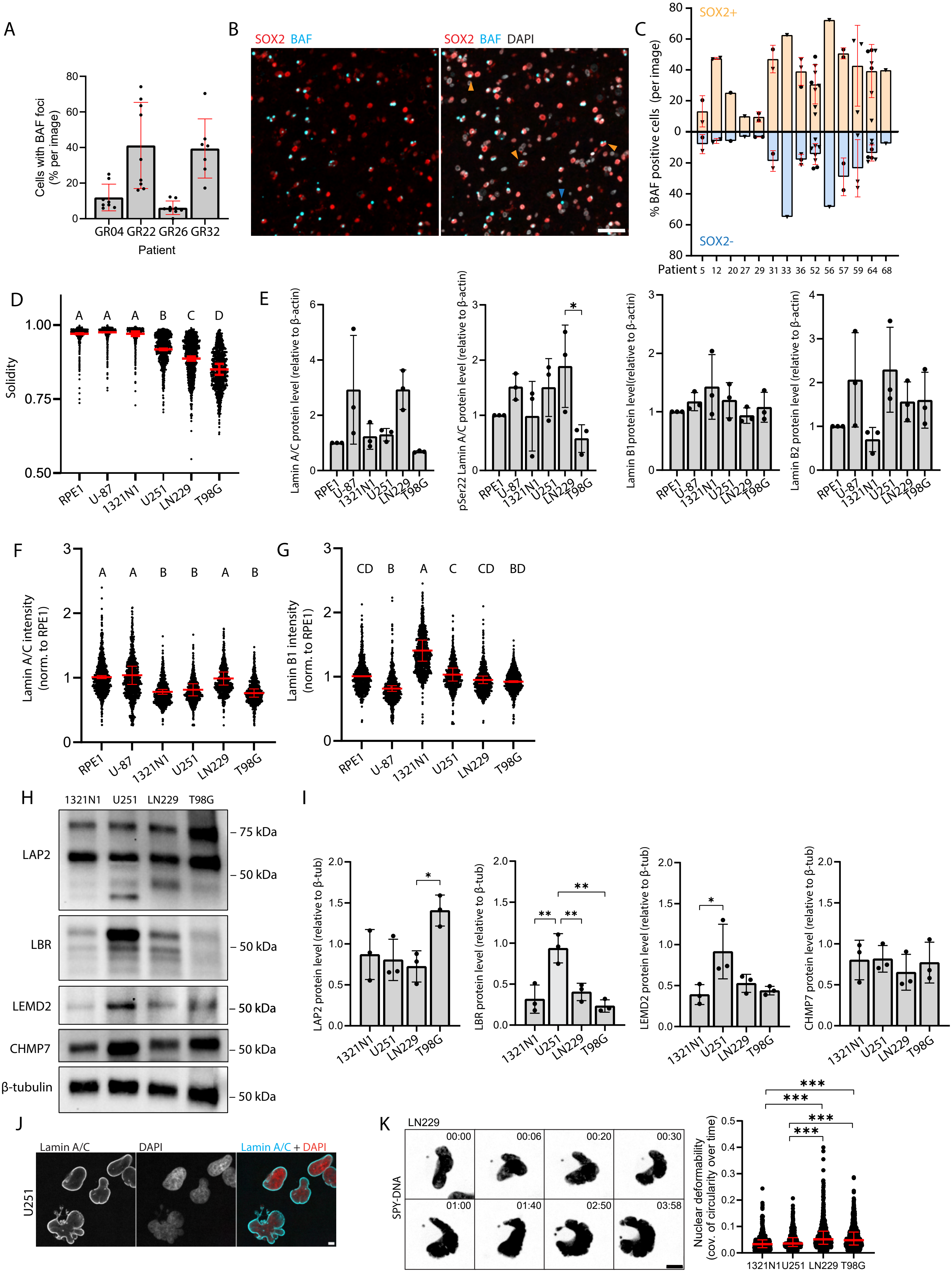

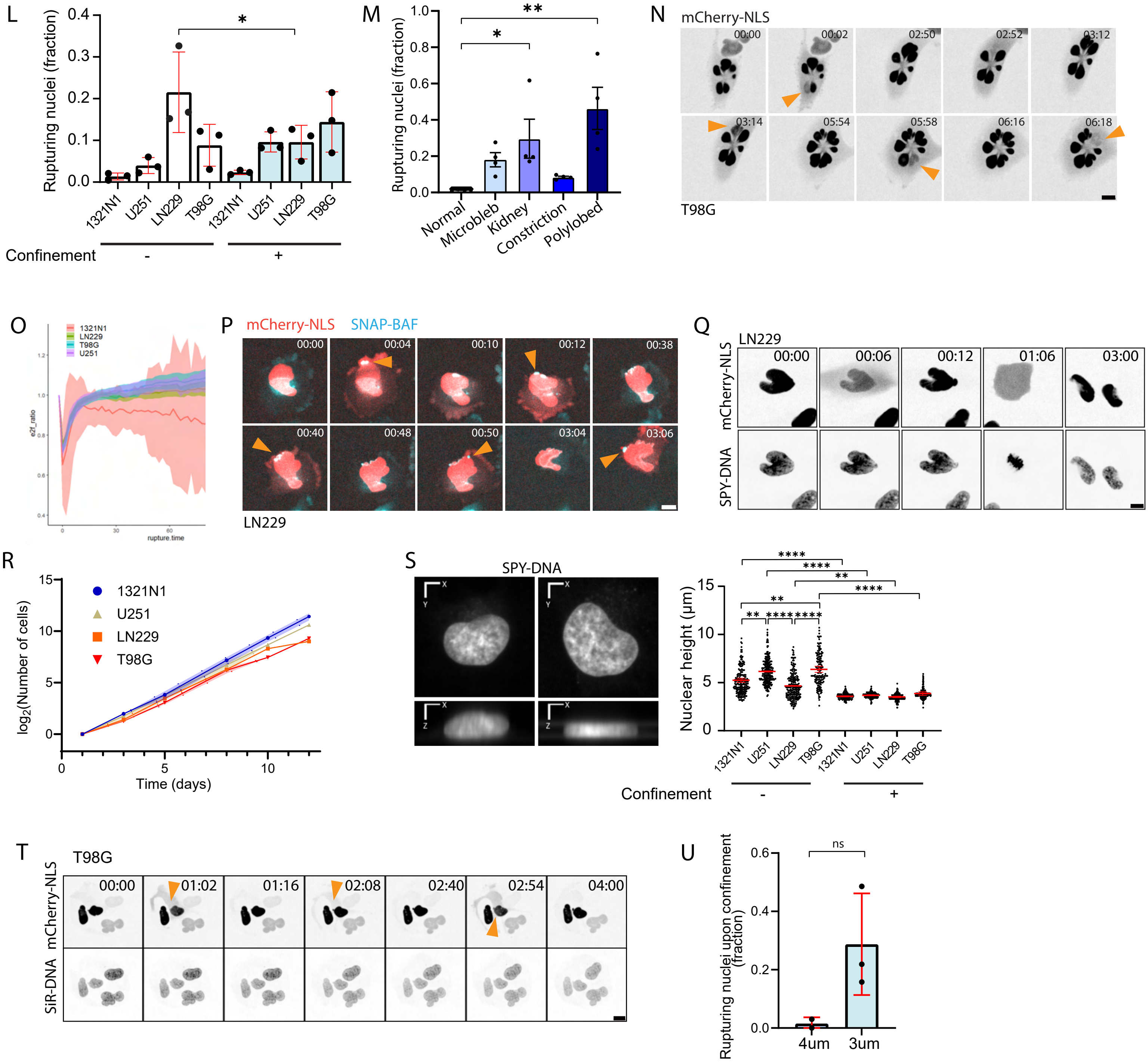

L
Rupturing nuclei (fraction)
0.4
0.3
0.2
0.1
0.0
*
1321N1
U251
LN229
T98G
1321N1
U251
LN229
T98G
Confinement
-
+
M
Rupturing nuclei (fraction)
1.0
0.8
0.6
0.4
0.2
0.0
*
**
Normal
Microbleb
Kidney
Constriction
Polylobed
N
mCherry-NLS
00:00
00:02
02:50
02:52
03:12
03:14
05:54
05:58
06:16
06:18
T98G
O
1321N1
LN229
T98G
U251
e2f_ratio
1.2
1.0
0.8
0.6
0.4
0
30
60
rupture.time
P
mCherry-NLS
SNAP-BAF
00:00
00:04
00:10
00:12
00:38
00:40
00:48
00:50
03:04
03:06
LN229
Q
LN229
mCherry-NLS
SPY-DNA
00:00
00:06
00:12
01:06
03:00
R
log$_2$(Number of cells)
15
10
5
0
1321N1
U251
LN229
T98G
0
5
10
Time (days)
S
SPY-DNA
X
Y
X
Y
X
Z
X
Z
Nuclear height (µm)
15
10
5
0
****
****
**
****
**
**
****
****
1321N1
U251
LN229
T98G
1321N1
U251
LN229
T98G
Confinement
-
+
T
T98G
mCherry-NLS
SiR-DNA
00:00
01:02
01:16
02:08
02:40
02:54
04:00
U
Rupturing nuclei upon confinement (fraction)
0.6
0.4
0.2
0.0
ns
4um
3um

### Supplementary figure 2

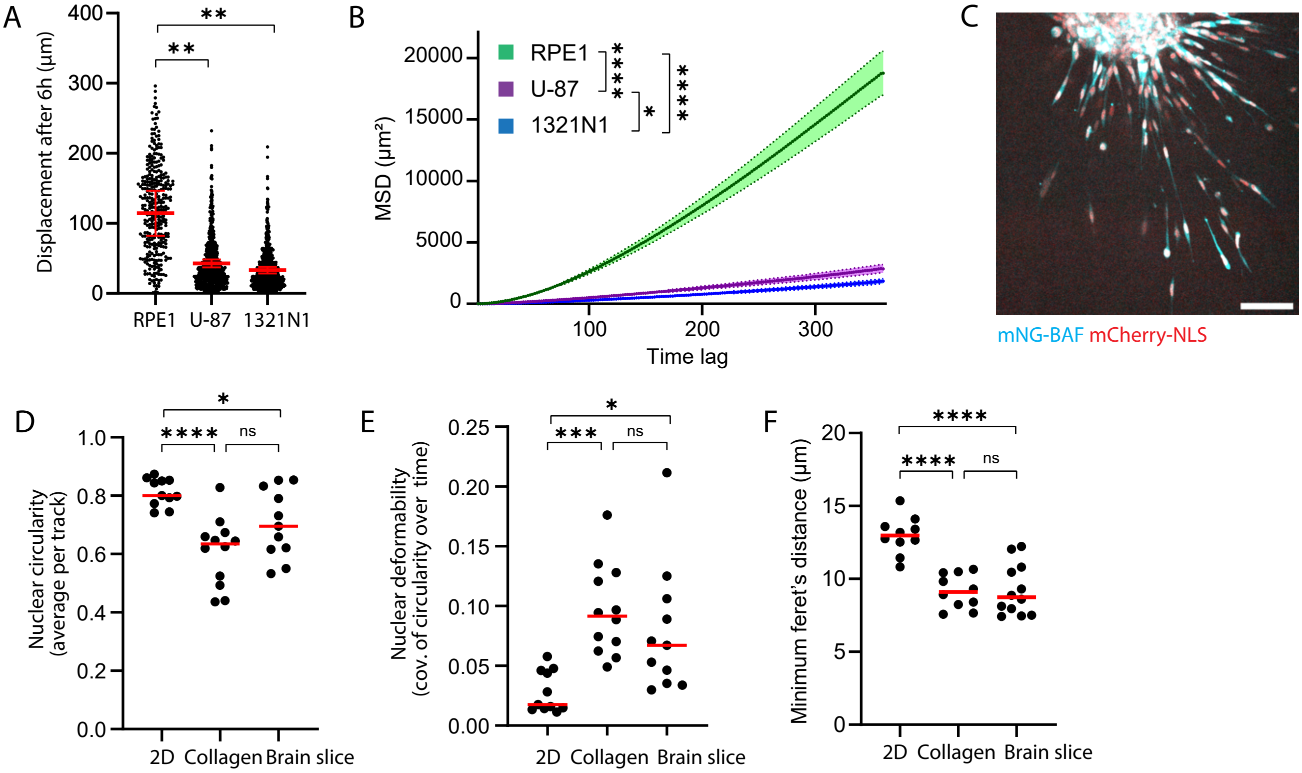

### Supplementary figure 3

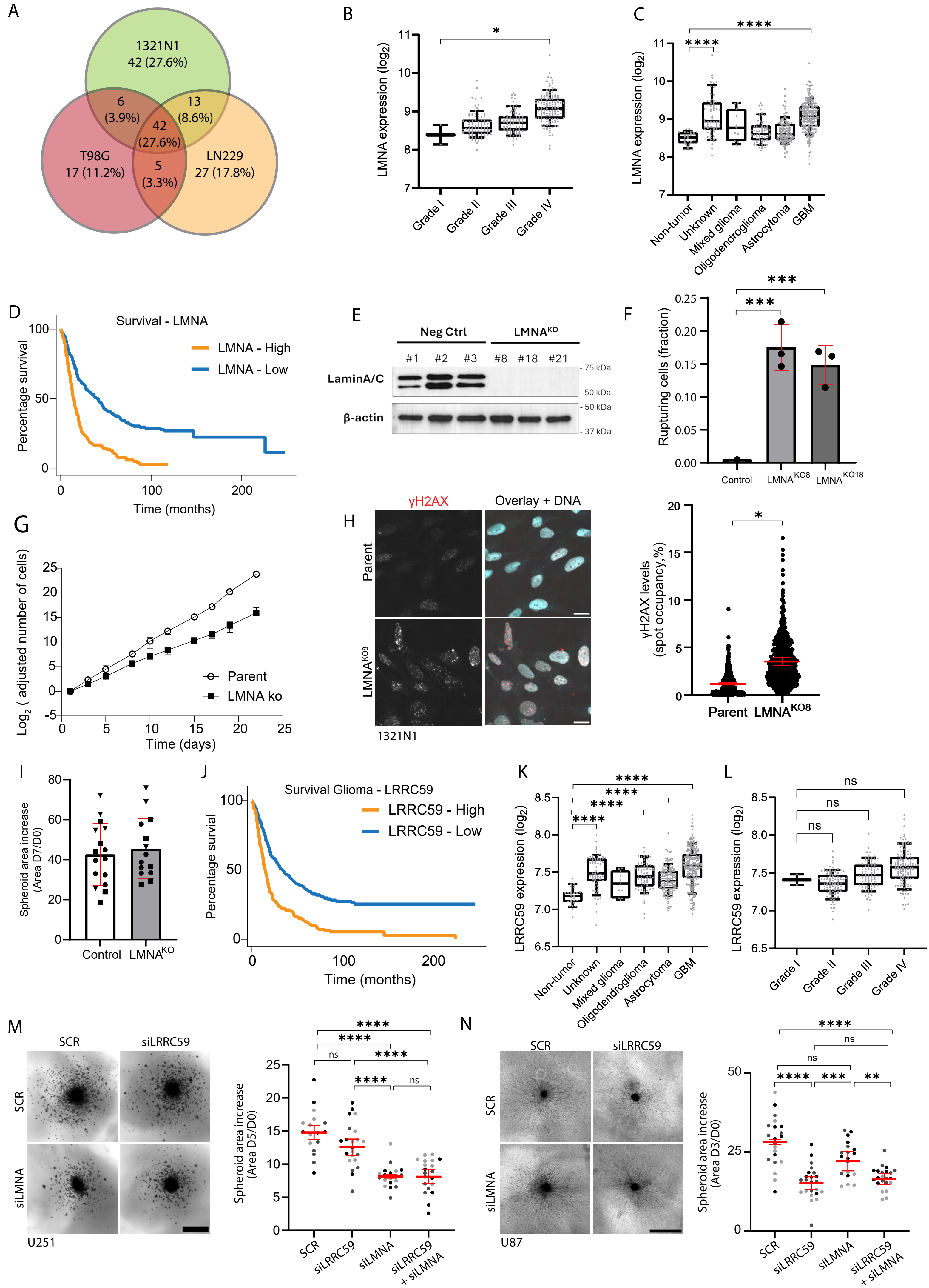

O

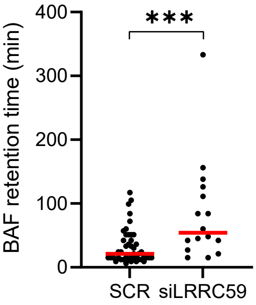

BAF retention time (min)
400
300
200
100
0
***
SCR
siLRRC59


P

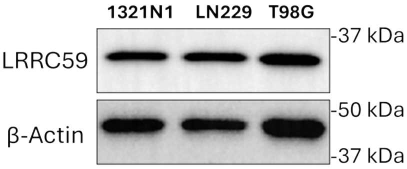

1321N1
LN229
T98G
LRRC59
-37 kDa
β-Actin
-50 kDa
-37 kDa


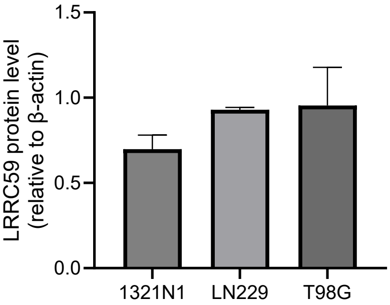

LRRC59 protein level
(relative to β-actin)
1.5
1.0
0.5
0.0
1321N1
LN229
T98G

### Supplementary figure 4

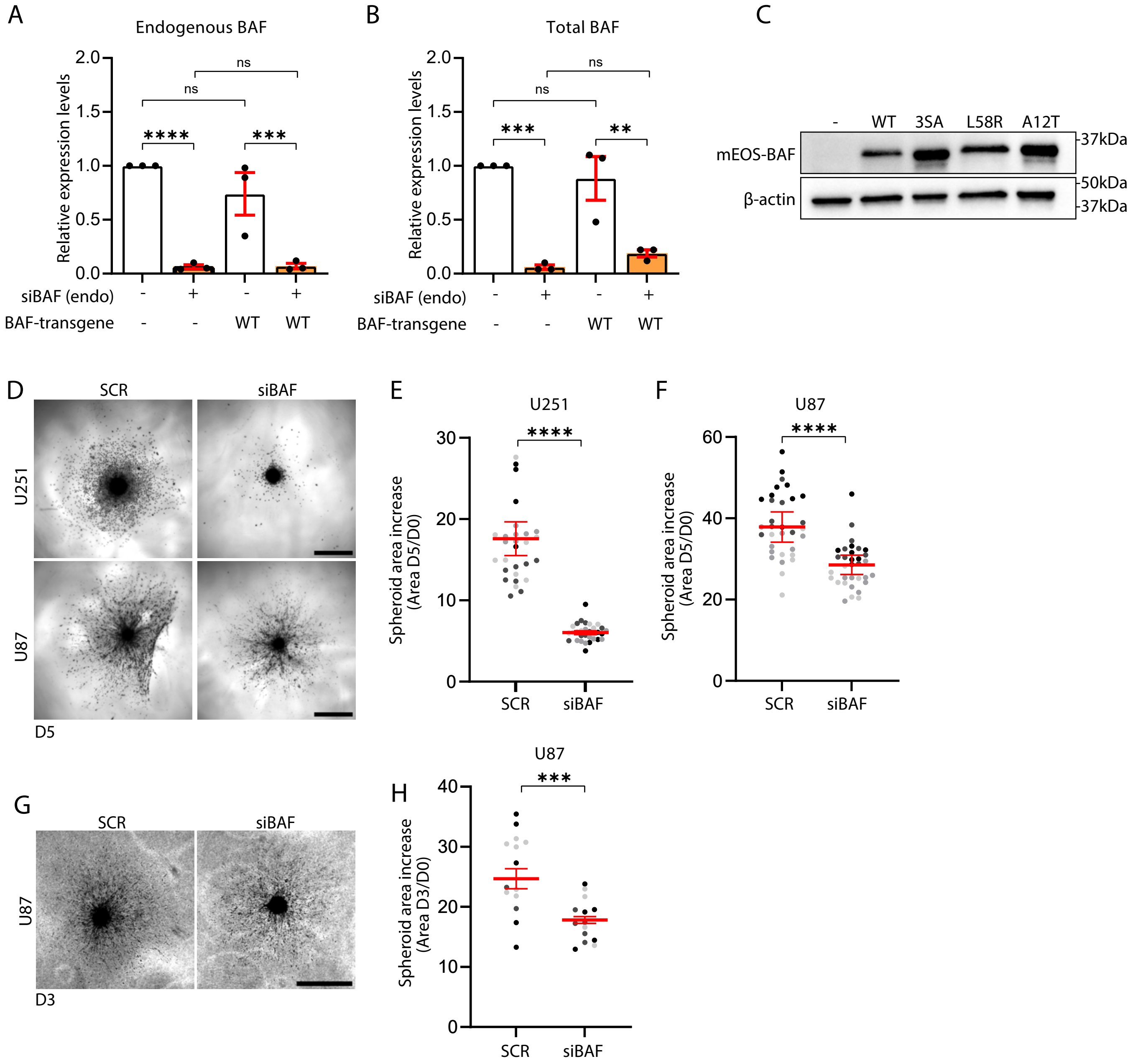

### Supplementary figure 5

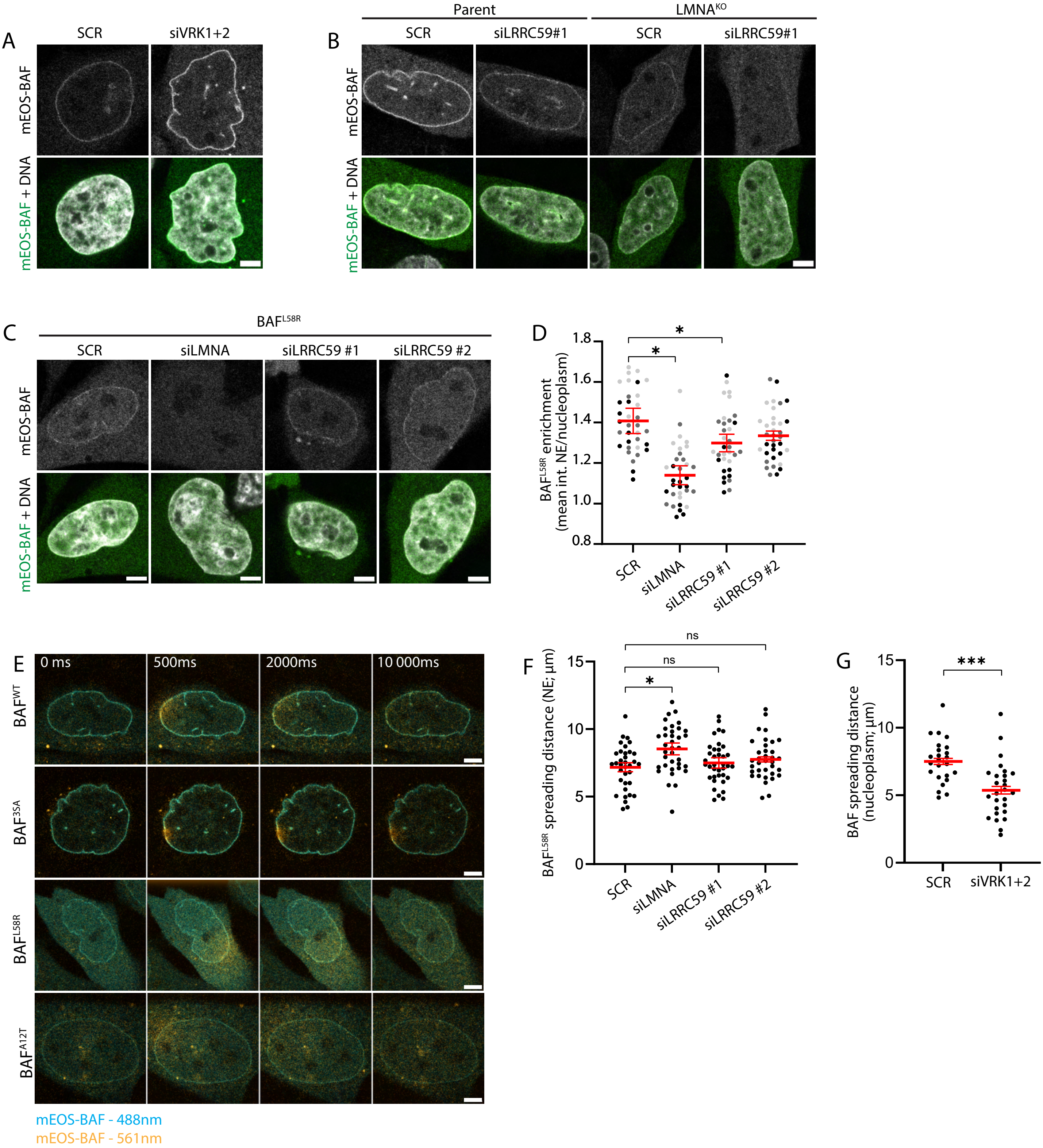

### Supplementary figure 6

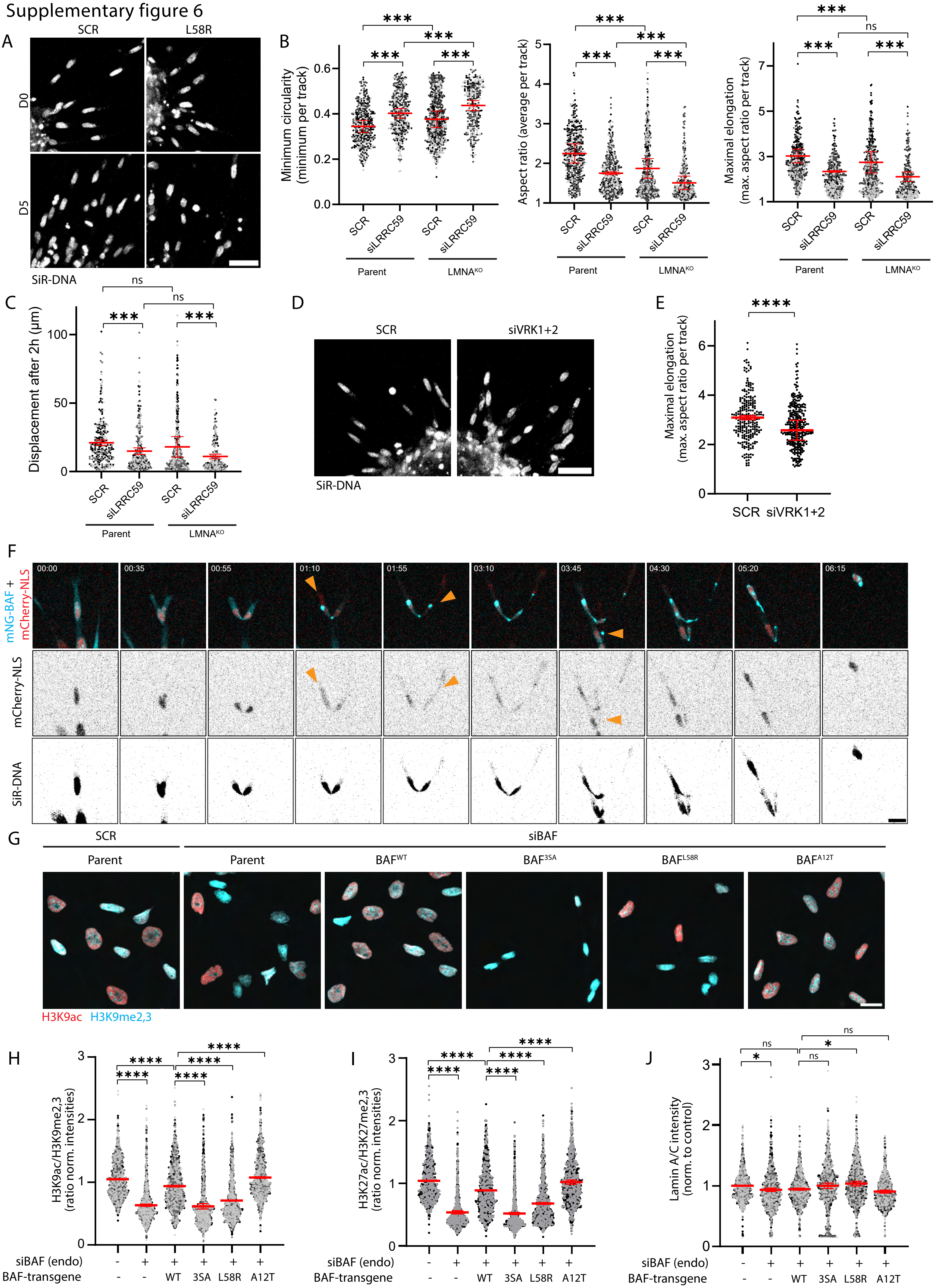

### Supplementary Figure 7

#### Uncropped Western Blots

##### Figure 1f

Lamin A/C

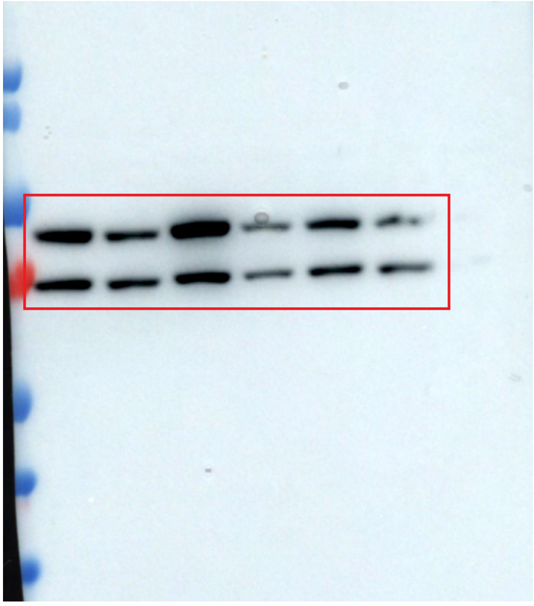

pS22 Lamin A/C

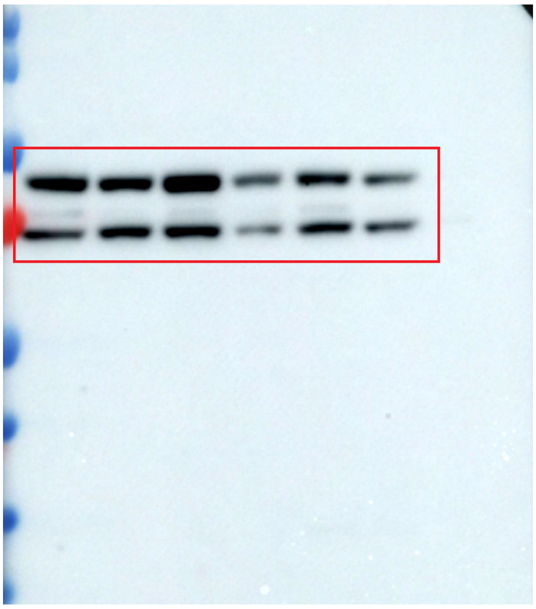

Lamin B1

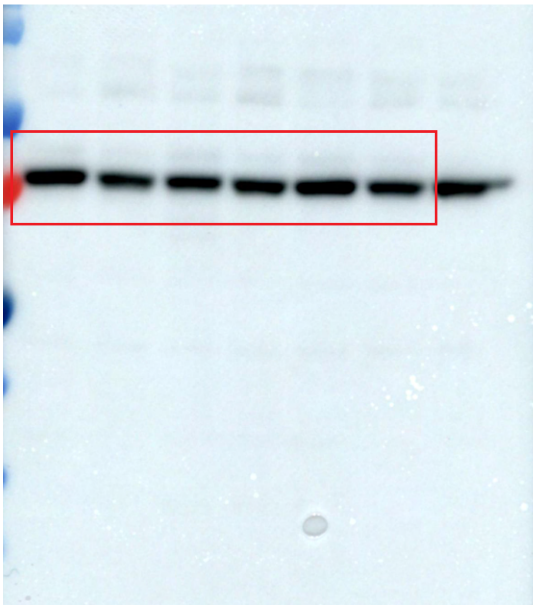

Lamin B2

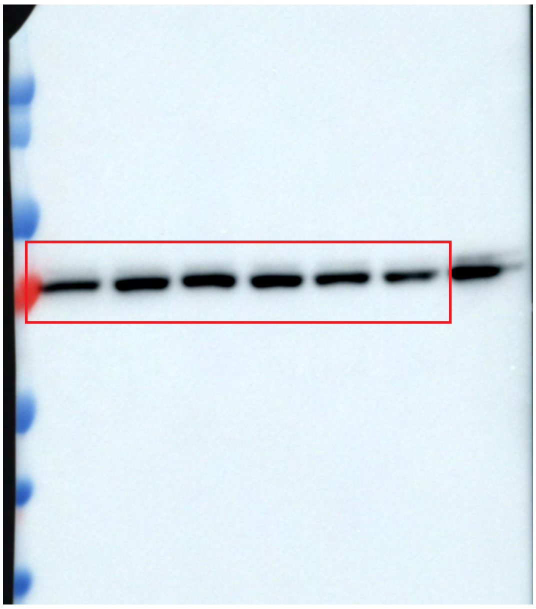

β-Actin

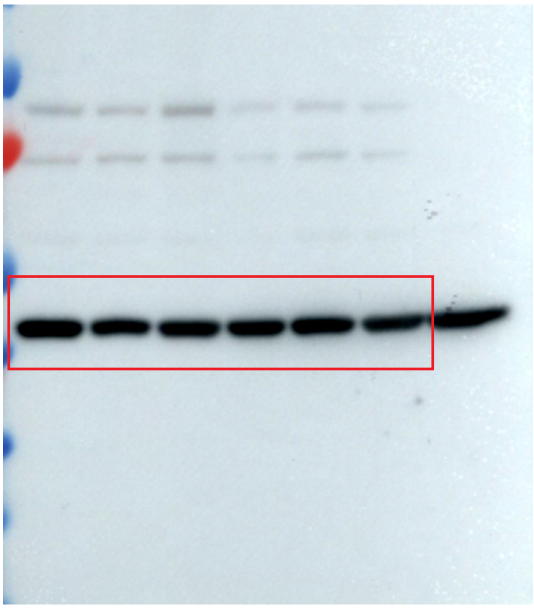

Supplementary Figure 7: Uncropped Western blots used in supplementary figures. Red rectangles indicate the cropped areas shown in the paper.

### Supplementary Figure 7 (continued)

#### Uncropped Western Blots

##### Supplementary Figure 1h

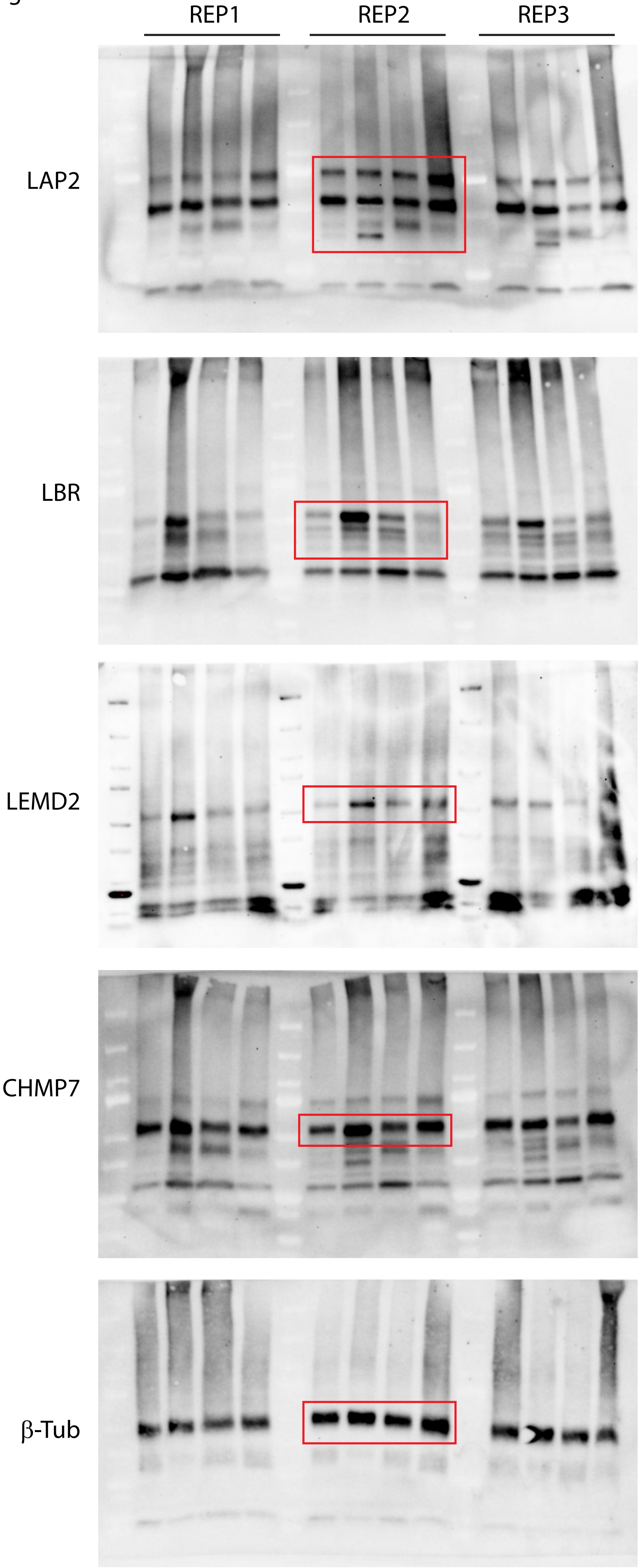


Supplementary Figure 7: Uncropped Western blots used in supplementary figures. Red rectangles indicate the cropped areas shown in the paper.

### Supplementary Figure 7 (continued)

#### Uncropped Western Blots

##### Supplementary Figure 3E

Lamin A/C

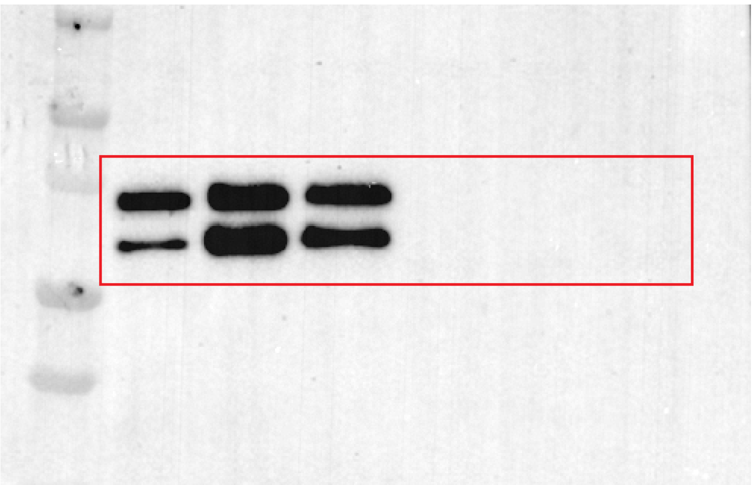

β-Actin

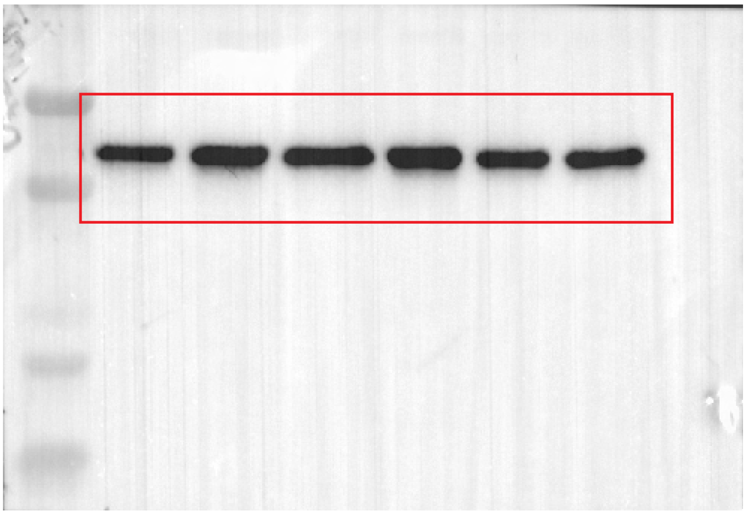

##### Supplementary Figure 3p

REP1 REP2 REP3

LRRC59

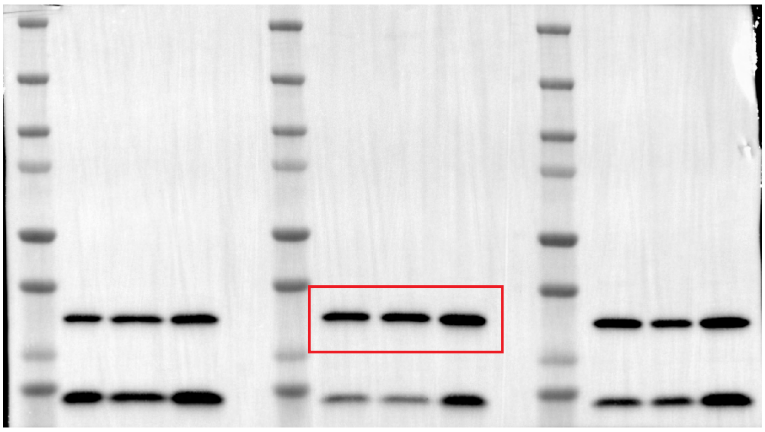

β-Actin

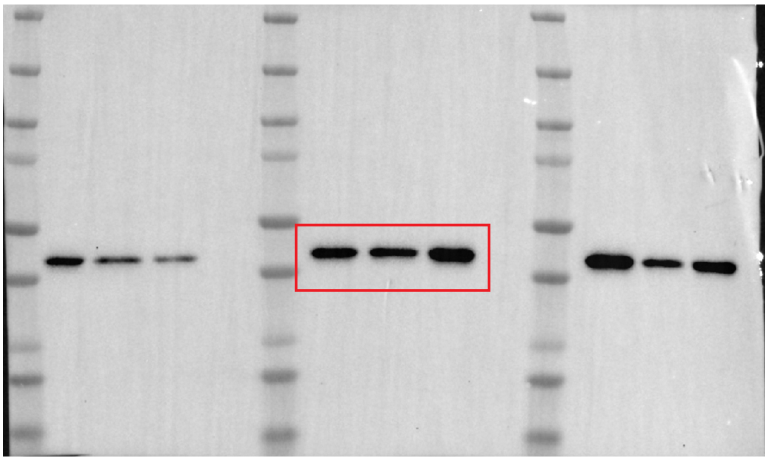

Supplementary Figure 7: Uncropped Western blots used in supplementary figures. Red rectangles indicate the cropped areas shown in the paper.

### Supplementary Figure 7 (continued)

#### Uncropped Western Blots

##### Supplementary Figure 4c

mEOS-BAF

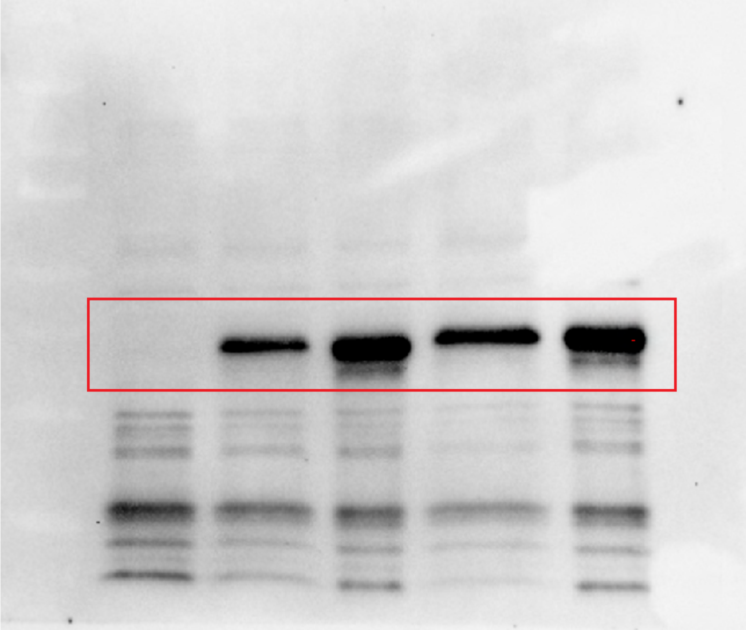

β-Actin

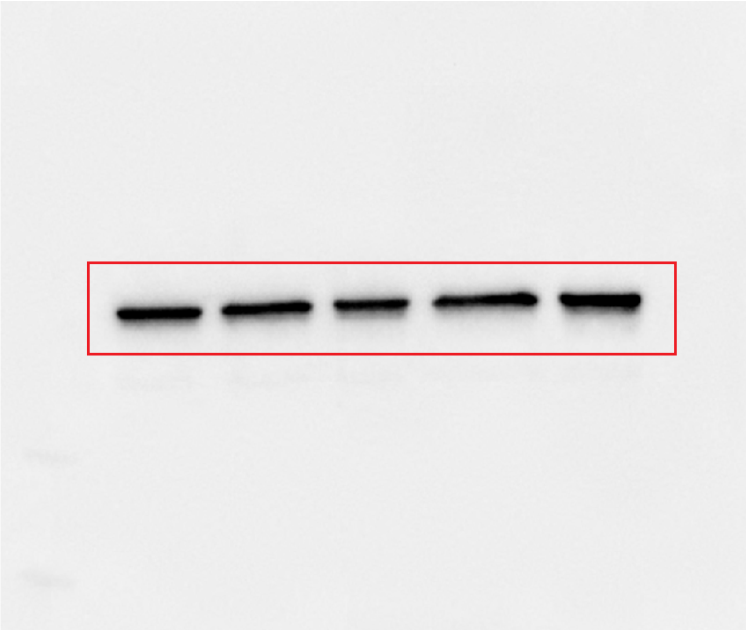

Supplementary Figure 7: Uncropped Western blots used in supplementary figures. Red rectangles indicate the cropped areas shown in the paper.
